# Multi-modular human-derived assembloids as a scalable platform for modelling inter-regional network dynamics

**DOI:** 10.64898/2026.12.02.770733

**Authors:** Giulia Parodi, Benedetta Galeazzo, Leonardo Della Mea, Fabio Falleroni, Giorgia Zanini, Sergio Martinoia, Monica Frega

## Abstract

The brain is organized into interconnected neuronal networks, whose communication is essential for brain function and is often altered in neurological disorders. How these neuronal networks organize their activity and communicate depends on multiple interacting factors, including their architecture and cellular composition. Human *in vitro* models, particularly brain organoid-based assembloids, offer opportunities to investigate communication between interconnected neuronal populations. However, disentangling the contributions of these factors remains challenging due to limitations in experimental control and restricted electrophysiological accessibility. Here, we developed and characterized a scaffold-free modular platform that enables human iPSC-derived neurospheroids to spontaneously establish inter-module functional connections, while providing direct electrophysiological access using high-density micro-electrode arrays (HD-MEAs). By independently varying inter-module connection type, module number, spatial arrangement, and cellular composition, we investigated how these features shape the functional organization of interconnected neuronal networks. We found that inter-module signal propagation was distance-dependent, with direct 3D coupling supporting faster and more reliable communication than 2D connections. Beyond physical connectivity, interconnected modules developed an intrinsic leader-follower organization, with one module preferentially initiating spontaneous synchronous events. This hierarchy was not fixed: targeted electrical stimulation reversed propagation direction and modified the subsequent balance of spontaneous inter-module leadership. Increasing module number revealed a non-linear relationship with functional complexity, which peaked in three-module configurations and was influenced by spatial geometry. Finally, we showed that cellular composition influences spontaneous network dynamics, with the impact of inhibition depending on how it is integrated within the assembloid. Together, these findings establish a versatile, scaffold-free human neuronal platform and provide new insights into how network organization and cellular composition shape functional dynamics, offering new opportunities to study inter-regional communication in health and disease.

## Introduction

The brain is characterized by a highly modular architecture composed of interconnected local networks linked through long-range projections, enabling communication between different regions. The degree of physical coupling between these modules, ranging from indirect projection-based connections to direct physical contact, shapes the nature and speed of inter-regional communication^1^. Characterizing inter-regional communication is crucial for gaining insights into brain function and disease mechanisms^2–4^. This is particularly important for disorders that arise not from dysfunction confined to a single region, but from disrupted communication between regions such as epilepsy, Parkinson’s disease or Alzheimer’s disease^5–7^. This has driven growing interest in developing *in vitro* neuronal models capable of reproducing interconnected neural networks and inter-regional communication.

Two-dimensional (2D) approaches, including patterned networks, have enabled the characterization of functional connectivity and signal propagation^1,8–10^. More recently, three-dimensional (3D) models have emerged to reproduce structural and functional features of the brain beyond those captured by 2D cultures^2,4,11^. Among these, brain organoids are particularly relevant due to their ability to spontaneously self-organize into complex multicellular structures that recapitulate key features of the *in-vivo* brain environment, including cellular heterogeneity, progenitor dynamics and tissue organization^11–13^. To model interactions between brain regions, brain organoids have been combined into assembloids, 3D structures generated by fusing two or more organoids representing distinct brain regions, such as cortex and thalamus, forebrain and hindbrain, or cortex and spinal cord^14,15^. This has allowed the characterization of inter-regional processes, such as interneuron migration^16^, corticothalamic communication^17^, and circuit-level dysfunction^16,18^.

However, despite their remarkable biological relevance, brain organoid systems present experimental limitations, particularly for studies requiring precise control over experimental conditions^15,19,20^. In these systems cellular composition and spatial organization are intrinsically linked, limiting their independent manipulation^21^. Additionally, variability in differentiation and self-organization can lead to substantial intra- and inter-batch differences, affecting experimental reproducibility^22^. Continued progenitor proliferation and increasing organoid size can limit nutrient and oxygen diffusion, potentially leading to necrotic core formation^19^, while prolonged maturation times can restrict the feasibility of systematic studies involving multiple experimental configurations^12^. Finally, electrophysiological recordings from organoid-based assembloids remain technically challenging and studies providing detailed electrophysiological studies are still limited^16,23–26^, despite its importance for investigating neuronal network dynamics and functional communication between regions^25,27–29^. Together, these limitations highlight the need for complementary 3D models that combine greater control over network architecture and cellular composition with detailed electrophysiological characterization of inter-module communication.

In this context, single neurospheroids offer a complementary approach. Rather than relying on self-organization, human induced pluripotent stem cells (hiPSCs)-derived single-neurospheroids are engineered by assembling predefined populations of already differentiated neural cell types, whose identity and proportions can be defined from the outset^24,28,30–33^. Cellular composition, density, cell-type ratios, and other experimental parameters can be directly tuned, providing a more controlled and reproducible system for investigating how specific properties influence neuronal network activity. Moreover, because these cells are differentiated before assembly, their proliferative capacity is substantially reduced, allowing better control over neurospheroid size and limiting the risk of necrotic core formation^30^. For the same reason, maturation times are markedly shorter than in brain organoids (i.e., two vs eight months)^12,34^.

These features make single neurospheroids particularly suited to quantitative functional assessment, including electrophysiological recordings^28,35^. This control comes with trade-offs: single neurospheroids do not recapitulate spontaneous tissue organization, layer formation, progenitor dynamics, and therefore cannot address the developmental questions for which brain organoids are particularly suited. Instead, they offer a simplified, tractable 3D system for answering targeted functional questions (e.g., how cellular composition or modular architecture shapes network activity).

Extending this experimental control from single neurospheroids to interconnected networks with increasing modularity would provide a new approach to studying inter-regional communication under controlled experimental conditions. Although previous studies have explored interconnected neurospheroids using microfluidic or scaffold-based approaches, a scaffold-free modular system combining spontaneous inter-module connection with high-resolution electrophysiological characterization has, to our knowledge, not yet been established^24,31,36,37^.

To address this gap, we developed and characterized a scaffold-free human-derived neurospheroid-based assembloid platform that allows systematic control over the type of inter-module connections, number of interconnected modules, their spatial arrangement, and their cellular composition, while providing direct electrophysiological access to each neural module via high-density micro-electrode arrays (HD-MEAs). We systematically characterized neuronal network dynamics across different modular configurations, varying the type of inter-module connection (i.e., 2D or 3D), the number of interconnected neurospheroids (i.e., from one to four), their spatial arrangement, and the excitatory/inhibitory composition of individual modules. We found that, in double-neurospheroid assembloids, direct 3D inter-module coupling enabled faster and more reliable signal propagation compared to 2D connection. Spontaneous activity propagation revealed a leader-follower hierarchy, which could be functionally reversed through targeted electrical stimulation. With increasing modularity, both the repertoire of spontaneous network dynamics and the complexity of responses to electrical stimulation peaked in triple-neurospheroid assembloids, with the latter also depending on the spatial arrangement of modules in quadruple-neurospheroid configurations. Finally, we demonstrated that the excitatory/inhibitory composition of individual modules shapes the network dynamics, with the effect of introducing an inhibitory module depending on the composition of the connected module.

Collectively, this modular platform allowed us to systematically analyse how network architecture and cellular composition shape emergent electrophysiological dynamics. By combining experimental control with high-resolution electrophysiological characterization, this platform provides a complementary approach to organoid-based models for investigating inter-regional communication and opens new opportunities for modelling network dysfunction in neurological disease.

## Results

### Human-derived assembloids form distinct yet connected functional modules

We generated human iPSC-derived neurospheroids following our previously established protocol^30^ as either purely excitatory (E) or mixed excitatory-inhibitory (i.e., 75% E and 25% I, 75E) networks. These single-neurospheroids served as the fundamental building blocks for the generation of increasingly complex modular assemblies, ranging from two-module to more elaborate multi-module networks (Fig. 1A, F).

**Figure 1:**
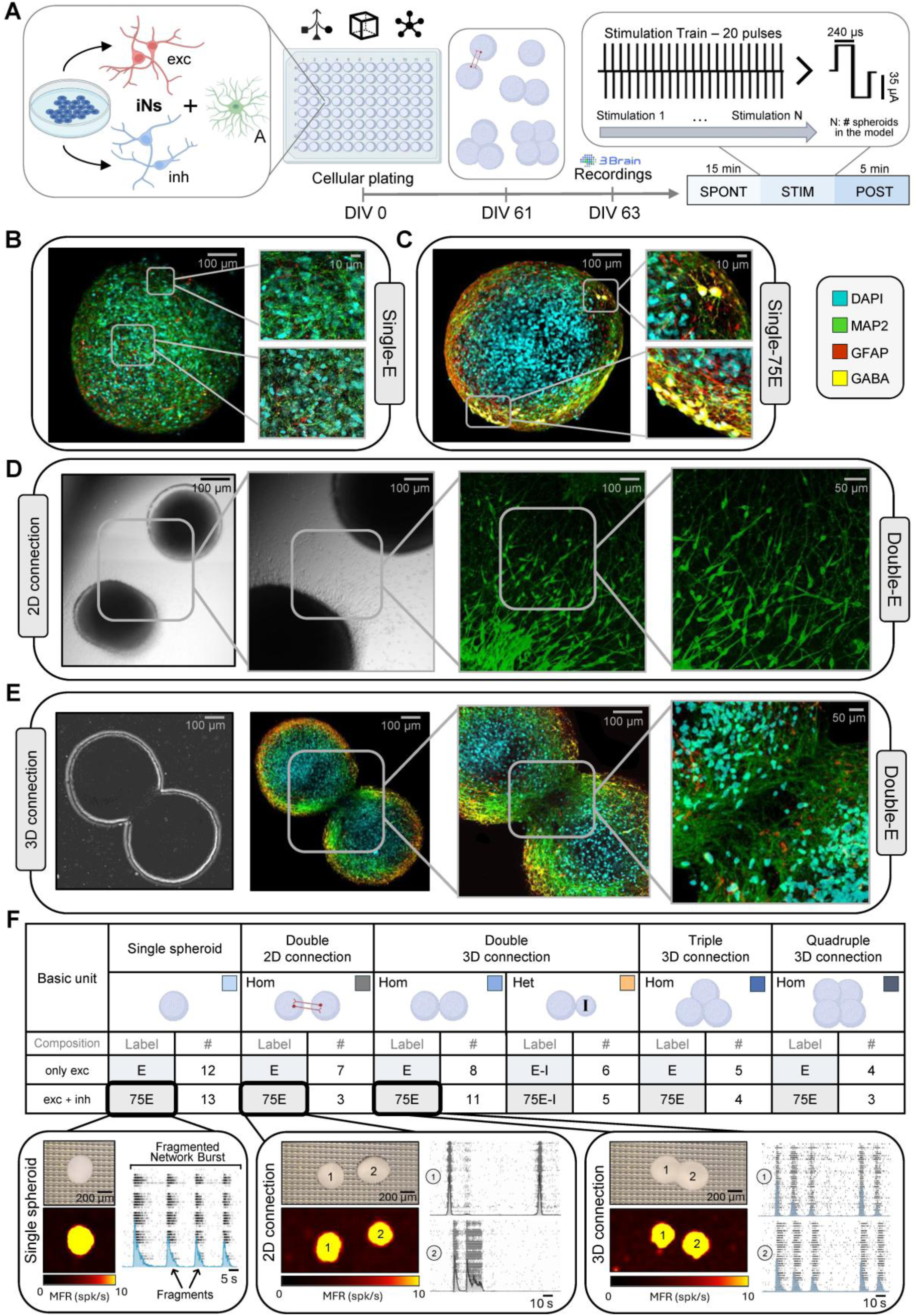
**A)** Schematic of the experimental workflow. hiPSC-derived induced neurons (iNs) were co-plated with rat astrocytes at DIV 0 to form neurospheroids. In this phase, two different single-neurospheroids were plated: single-E with only excitatory neurons and single-75E with 75% of excitatory neurons and 25% of inhibitory neurons. At DIV 61, assembloids were pre-assembled and placed on HD-MEAs (3Brain). At DIV 63, spontaneous activity was recorded for 15 minutes, followed by electrical stimulation (20 biphasic pulses per spheroid, ±35 µA, 240 µs) and a 5-minute post-stimulation recording. B-E) Confocal microscopy images of single-neurospheroids **(B, C)**, double-E with 2D connection **(D)**, and double-E with 3D connection **(E)**. Cultures were stained for MAP2 (green), GFAP (red), GABA (yellow), and DAPI (blue). **F)** Overview of all experimental configurations and sample sizes. Single-E or single-75E were assembled obtaining double-, triple-, or quadruple-assembloids. *<u>On bottom:</u>* boxes with activity of representative single-75E, double-75E with 2D connection, and double-75E with 3D connection. In each box, optical microscopy images on MEAs active area, mean firing rate (MFR) heatmaps, and one- and two-minute window raster plots showing fragmented network bursts (fNBs) where individual peaks of the instantaneous firing rate (IFR) identify the burst fragments (bin size 10 ms) are reported.

Single-neurospheroids immunofluorescence staining highlighted MAP2-positive cells and thereby confirmed neuronal identity with the presence of well-differentiated neuronal populations in both single-E (Fig. 1B) and single-75E (Fig. 1C) neurospheroids. Moreover, in the latter, GABA-positive cells were clearly identifiable, consistent with the expected inhibitory component (Fig. 1C).

Building on these single-neurospheroids, we first established the feasibility of modular assembloids by generating double-neurospheroid assembloids composed of two identical modules (double-E and double-75E). Two assembly strategies were explored. In the 2D configuration (2D connection, Fig.1D), the two modules were placed in close proximity, but not in direct contact, allowing neurites and cell bodies to extend across the planar surface and establish functional connections between the modules. In the 3D configuration (3D connection, Fig.1E), the two modules were physically coupled, creating a direct interface between them.

To characterize the resulting assembloids, we performed immunofluorescence staining. In the 2D connection (Fig. 1D), the two modules established contact exclusively through neuronal projections at their bases, while the neurospheroid bodies remained distinct. In contrast, in the 3D connection (Fig. 1E), both cellular migration and neuronal projections across the interface between the two neurospheroids were observed, while preserving the morphological identity of each single-neurospheroid without complete fusion.

Having established the double-neurospheroid assembloid, we next expanded the platform by generating triple- and quadruple-neurospheroid assembloids composed of identical modules using the 3D connection configuration (Fig. 1F, S1B-C). The same modular strategy also enabled the generation of double-neurospheroid assembloids by pairing the basic units (E or 75E) with an inhibitory neurospheroid (I) (Fig. 1F).

Assembloids were placed on high-density micro-electrodes arrays (HD-MEAs), devices that enable to observe and characterize their electrophysiological activity (sample sizes summarized in the table in Fig. 1F). Representative electrophysiological recordings of a single-neurospheroid and double-neurospheroid assembloids in 2D and 3D connection configurations are shown in Figure 1F. All assembloids successfully adhered to the MEA surface, displaying widespread spontaneous activity, alternating between sparce spiking and synchronized events. The latter occurred either as isolated events characterized by a single peak (single network bursts, sNBs) or as fragmented events consisting of multiple peaks occurring in rapid succession (fragmented network bursts, fNBs, Fig. 1F)^38^ . Network activity was observed in both 2D- and 3D-connected modules (Fig. 1F, second and third insets).

### Inter-module activity propagation follows a distance-dependent regime and can be directionally controlled by electrical stimulation

To investigate whether the two modules of double-neurospheroid assembloids were functionally connected, we first evaluated the spontaneous activity of both 2D and 3D connection configurations (Fig. 2A). Raster plots of spontaneous activity revealed network burst events that propagated from one module to the other with a short delay, suggesting propagation between the two. The temporal distance between these propagating events appeared wider in the 2D connection (mean ± SEM: 2.26 ± 0.42 s) compared to the 3D connection (0.25 ± 0.05 s, p = 0.0012, Fig. 2A), and more events were propagating in the 3D connection (Fig. 2B, p < 0.0001).

**Figure 2:**
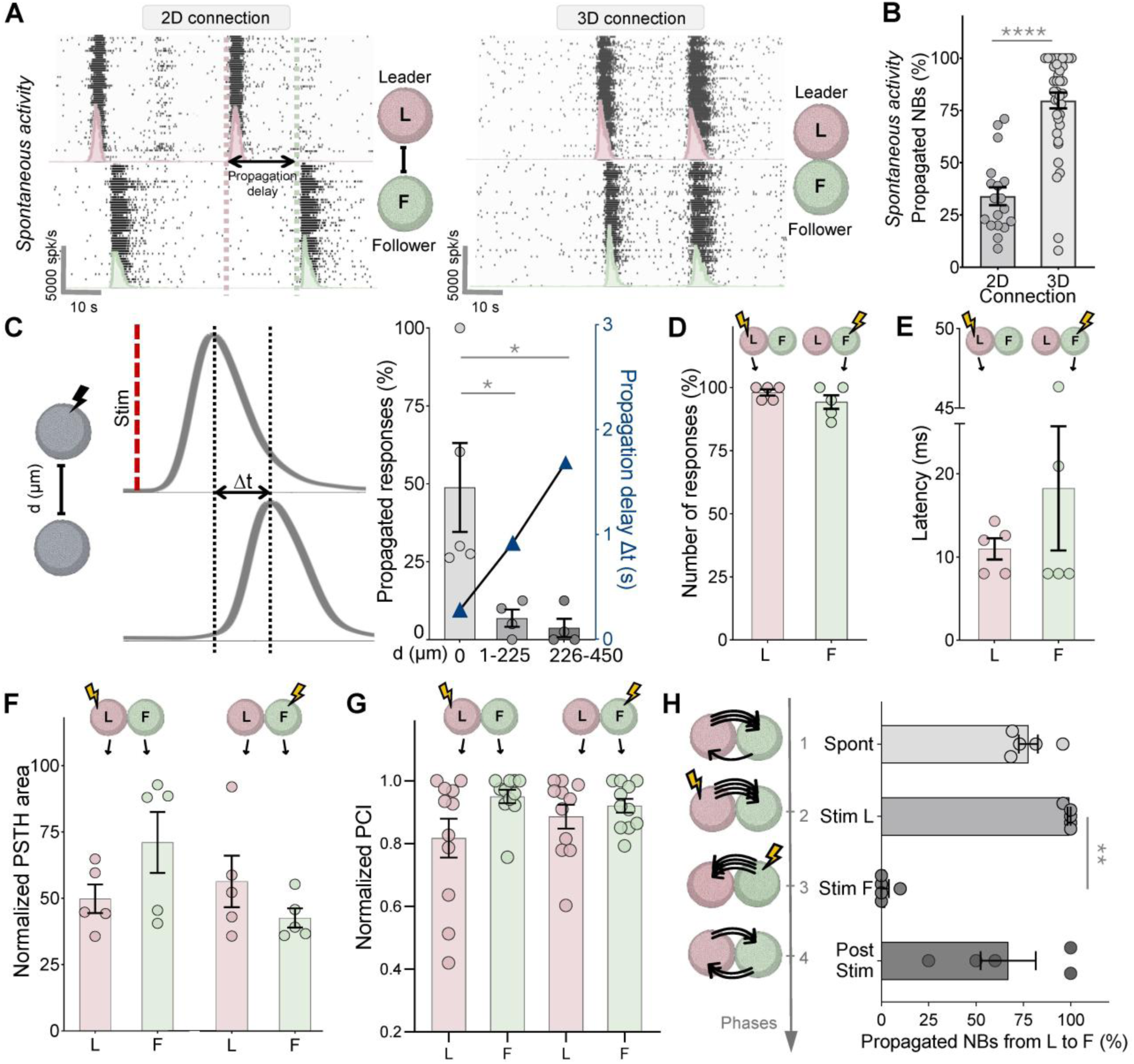
**A)** Representative one-minute raster plots showing the spontaneous electrophysiological activity in which Leader (L) is on top in pink and the Follower (F) is on bottom in green of double-E with 2D (left) and 3D (right) connections. Individual peaks of the instantaneous firing rate (IFR) identifying the burst fragments are overlapped (bin size 10 ms). **B)** Percentage of network bursts (NBs) propagated from Leader to Follower for 2D and 3D connections in spontaneous activity. **C)** *<u>Left</u>:* scheme illustrating the propagation delay (Δt) between Leader and Follower NBs. *<u>Right</u>*: percentage of propagated responses from stimulated to non-stimulated module (grey, left axis), and propagation delay Δt (blue, right axis) as a function of distance between modules d(μm) grouped as 0 (3D connection), and 1–225 μm, and 226–450 μm (2D connection). **D–F)** Bar plots showing the percentage of evoked responses **(D)**, latency **(E)**, and normalized PSTH area **(F)** computed in Leader and Follower upon electrical stimulation. The lightning bolt in the scheme indicates the stimulated spheroid. **G)** Bar plot (bottom) showing the normalized Perturbational Complexity Index (PCI) values computed for Leader and Follower upon electrical stimulation. **H)** *<u>Left</u>*: representative case illustrating the four experimental phases (i.e., spontaneous activity ‘Spont’, stimulation of leader ‘Stim L’, stimulation of follower ‘Stim F’, and post-stimulation phase ‘Post Stim’), in which each arrow represents 3 propagated NBs. *<u>Right</u>*: average percentage of NBs propagated from L to F across the four phases. In all bar plots, data are represented as mean ± SEM, while each dot represents one assembloid (B, C, H) or the averaged value across stimulations for each module (D-G) (* refers to p < 0.05; ** p < 0.01, *** p < 0.001, **** p < 0.0001, Mann Whitney test or Kruskal-Wallis with Dunn’s correction).

Moreover, we observed that in both 2D and 3D connection configurations most network burst events originated from the same neurospheroid (mean ± SEM: 76 ± 7 % and 80 ± 4 % of all network burst, respectively, Fig. 2A). This allowed us to identify a leader (L, in pink) and a follower (F, in green) within the double-neurospheroid assembloids, highlighting a preferential directionality of the signal (from L to F) within the *in vitro* system (Fig. 2A).

To confirm that this propagation reflected genuine functional connection between modules, rather than coincidental co-activity, we selectively stimulated one module and measured whether and how the signal propagated to the other. Stimulation confirmed that the signal propagated between modules, with a higher number of propagated events in the 3D connection (Fig. 2C, d = 0 µm), consistent with the spontaneous activity results. Propagation also became slower as inter-module distance increased (Fig. 2C).

We then explored separately the evoked activity of leader and follower. Regardless of leader or follower, both modules reliably responded to electrical stimulation when directly stimulated, approaching 100% of reliable responses (Fig. 2D). Nonetheless, follower - when stimulated - exhibited a slightly slower (Fig. 2E) and weaker (quantified by the Post Stimulus Time Histogram (PSTH) area, Fig. 2F) response with respect to the stimulated leader, although not statistically significant.

We examined the PSTH area to evaluate how strongly electrical stimulation recruited the non-stimulated module. PSTH area of was consistently larger in the non-stimulated modules than in the stimulated one, regardless of which module acted as the stimulation site (Fig. 2F). Nevertheless, leader stimulation evoked a slightly stronger response in the follower module with respect to the contrary (Fig. 2F). By computing the Perturbational Complexity Index (PCI), which is a quantitative metric used to evaluate the complexity of neuronal network response to perturbation, we found a mild trend with the highest PCI values in the follower module when the leader was stimulated (Fig. 2G).

Finally, we analysed the role of the leader before (phase 1), during (phase 2 and 3) and after (phase 4) the electrical stimulation to evaluate changes in the directionality of the signal induced by the neuromodulation (Fig. 2H). In an illustrative example (left panel in Figure 2H), we observed that during Phase 1 (spontaneous activity), one neurospheroid was evidently the assembloid’s leader, directing network events at approximately a 3:1 ratio. During the second phase with the electrical stimulation delivered in the leader, all events started from the leader. By changing the stimulation site and delivering the pulses in the follower neurospheroid, the directionality of the network events completely changed with the 100% of events starting from the follower and propagating to the leader. In the post-stimulation (resting) phase, the assembloid’s equilibrium shifted compared to initial Phase 1, with events equally initiated by leader and follower units. This stimulation-induced shift in network event directionality was observed, on average, across all analysed assembloids, with a persistent change in the directionality of network events coherent with the stimulated neurospheroid, and a recalibration of contributions in the post-stimulation phase (Fig. 2H).

### Module number shapes network complexity and dynamics

To investigate the role of modularity, we asked how increasing architectural complexity, that is, increasing the number of interconnected modules, shapes network dynamics. To this end, we generated assembloids comprising one, two, three, and four identical neurospheroids (single-, double-, triple-, quadruple-E and single-, double-, triple-, quadruple-75E) and systematically analysed their electrophysiological dynamics and complexity, as well as the repertoire of emergent activity trajectories.

Single-neurospheroids (single-E and single-75E) exhibited spontaneous activity alternated between sparse spiking, single and fragmented network bursts (Fig. 1F). Single-E and single-75E differed markedly in their fNBs dynamics. On average, single-E neurospheroids displayed more fNBs, characterized by longer durations than single-75E (Fig. S7, S8, Labels 16-22). When electrically stimulated, all single-neurospheroids reliably and rapidly recruited the entire network into a synchronized response (Fig. 3A).

**Figure 3:**
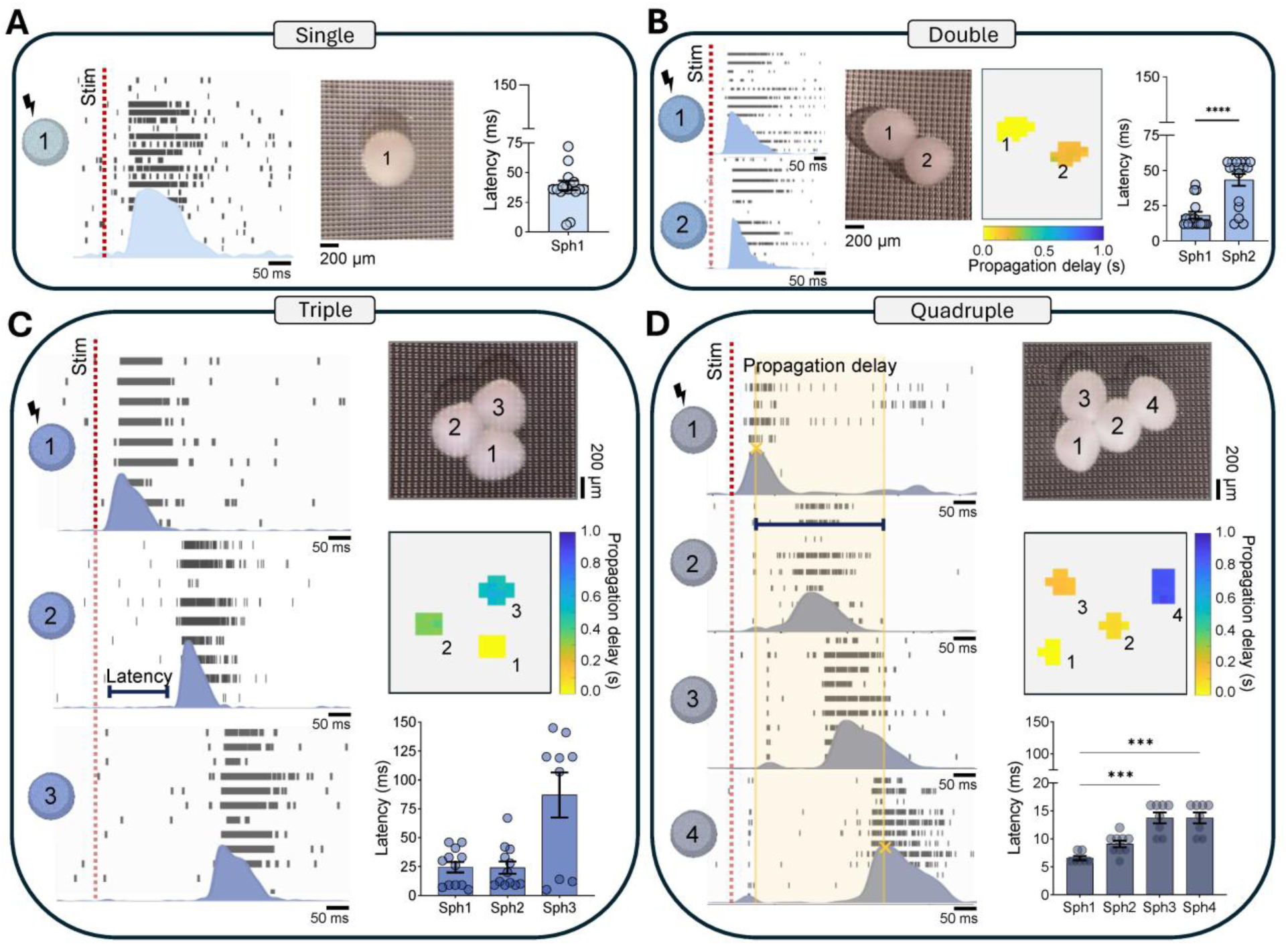
**A-D)** Representative evoked activity profiles of single-E **(A)**, double-E **(B)**, triple-E **(C)**, and quadruple-E **(D)** assembloids (75E assembloids exhibited comparable propagation). *<u>Left</u>:* raster plots of 0.5 seconds with overlapped cumulative instantaneous firing rate (IFR) profiles (bin size 10 ms) for each module during electrical stimulation. Stimuli (red dashed lines) were emitted from module #1. *<u>Right from top to bottom</u>:* images of assembloids on the active area of MEAs; heatmaps representing the propagation delay with respect to PSTH peak of the stimulated module (#1); bar plot representing the latency (i.e., temporal distance between the stimulus emission and the PSTH) for each module. In all bar plots, data are represented as mean ± SEM, while each dot represents one module’s stimulation (* refers to p < 0.05; ** p < 0.01, *** p < 0.001, **** p < 0.0001, Mann-Whitney test or Kruskal-Wallis test with Dunn’s correction).

Having characterized the dynamics of single-neurospheroids, we next asked whether these units established functional connections when organized into multi-module assembloids. To this end, we examined signal propagation following electrical stimulation. In all double-, triple-, and quadruple-neurospheroids assembloids, the directly stimulated neurospheroids exhibited shorter response latencies, followed by the sequential recruitment of the remaining modules through propagating evoked events, ultimately engaging the entire assembloid network. With functional connection across modules established, we compared overall network dynamics using radar plots showing MEA electrophysiological parameters for single-, double-, triple-, quadruple-E and -75E assembloids (Fig. 4A, B). The comparison revealed that single-neurospheroids consistently differed from all assembloids in their electrophysiological parameters, whereas double-, triple-, and quadruple-neurospheroid assembloids were remarkably similar to one another. Sparse Linear Discriminant Analysis (SLDA) further highlighted these differences with single-neurospheroids forming a separate cluster from assembloids (Fig. 4C, E). It categorized triple-E assembloids as a distinct, well-separated cluster, while double-E and quadruple-E largely overlapped (Fig. 4C). Mean firing rate and burst duration were the parameters that most strongly distinguished triple-E from double-E and quadruple-E assembloids (Fig. S7). In contrast, double-, triple-, and quadruple-75E assembloids were not clearly discriminated, with the three groups showing substantial overlap (Fig. 4E).

**Figure 4:**
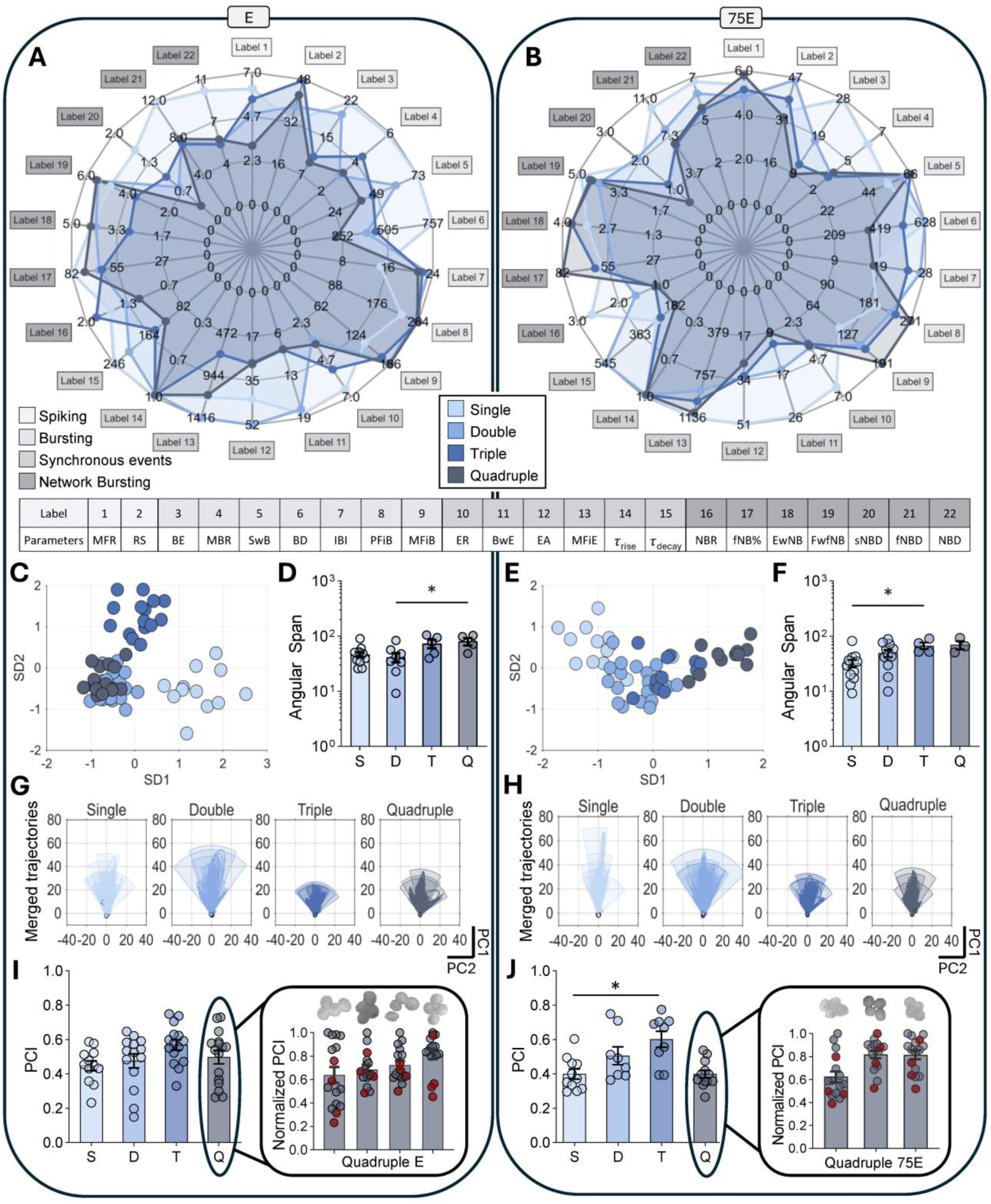
**A-B)** Radar plots of single-, double-, triple-, and quadruple-assembloids, representing average values of spontaneous activity features for ‘E’ **(A)** and ‘75E’ **(B)** building blocks. **C, E)** Sparse Linear Discriminant Analysis classification for the considered assembloids based on parameters in panel A and B. **D, F)** Bar plot showing the angular span quantification for single (S), double (D), triple (T), and quadruple (Q) assembloids, in which each dot represents one assembloid. **G-H)** Merged trajectories of representative cultures with ‘E’ **(G)** and ‘75E’ **(H)** building blocks for single-, double-, triple-, and quadruple-assembloids. **I-J)** Perturbational Complexity Index (PCI) of single-, double-, triple, and quadruple-E (I) and 75E (J) assembloids. Each dot represents the averaged PCI calculated for an individual module across stimulation sessions. Insets show normalized PCI values of individual neurospheroids within four quadruple-assembloids. Four stimulation sessions were performed per assembloid, targeting a different neurospheroid in each session, resulting in 16 PCI values per configuration. Data are normalized with respect to the maximum PCI value across the 16 measurements. Red dots indicate the directly stimulated neurospheroid in each session, while gray dots represent the non-stimulated neurospheroids. In all bar plots, data are represented as mean ± SEM (* refers to p < 0.05; One-way ANOVA with Tukey’s correction (D), Kruskal-Wallis with Dunn’s correction (F), or Linear Mixed Model (I, J)).

To test whether increasing architectural complexity enriched the network’s dynamic repertoire, we examined how the collective activity of each configuration evolved over time, represented as a trajectory through a low-dimensional space, where each point reflects the network’s activity pattern at a given moment (see Methods). We then computed the angular span of each trajectory, with a wider span indicating a wider repertoire of spontaneous activity patterns. In both E- (Fig. 4D) and 75E- (Fig. 4F) assembloids, angular span increased notably with the triple-neurospheroid assembloids and then plateaued at the quadruple ones, as could also be appreciated qualitatively from the trajectory plots (Fig. 4G, H).

Finally, we assessed neuronal network complexity in response to electrical stimulation by evaluating the Perturbational Complexity Index (PCI), with higher values indicating greater complexity. In both E- and 75E-assembloids, PCI values followed the same trend, peaking at the triple-neurospheroid assembloids and decreasing with the quadruple ones, although statistically significant only for the 75E-assembloids (Fig. 4I, J). This trend suggested that complexity does not scale linearly with modularity. Since increasing the number of modules also increases the number of possible spatial arrangements between them, we next asked whether PCI varied depending on the specific geometry of each quadruple-neurospheroid assembloid. Indeed, distinct PCI levels emerged depending on module arrangement in both quadruple-E and quadruple-75E assembloids. Within each quadruple assembloid, the directly stimulated module (represented as red dot in Fig. 4I, J) exhibited lower PCI values than the non-stimulated modules during the same stimulation session (insets, Fig. 4I, J).

### Modular cellular composition differentially shapes spontaneous network dynamics

Having characterized how network connectivity and modularity influence neuronal dynamics, we next investigated the role of cellular composition by comparing four double-neurospheroid assembloid configurations: (1) double-E, composed of two E modules; (2) double-75E, composed of two 75E modules; (3) double-EI, composed of one E and one inhibitory (I) module; and (4) double-75EI, composed of one 75E and one I module.

Radar plot providing a multidimensional electrophysiological fingerprint revealed distinct activity profiles across the four configurations (Fig. 5A). Among them, the double-EI assembloid displayed the most divergent activity profile. In contrast, only subtle changes were observed between double-75E and double-75EI.

**Figure 5:**
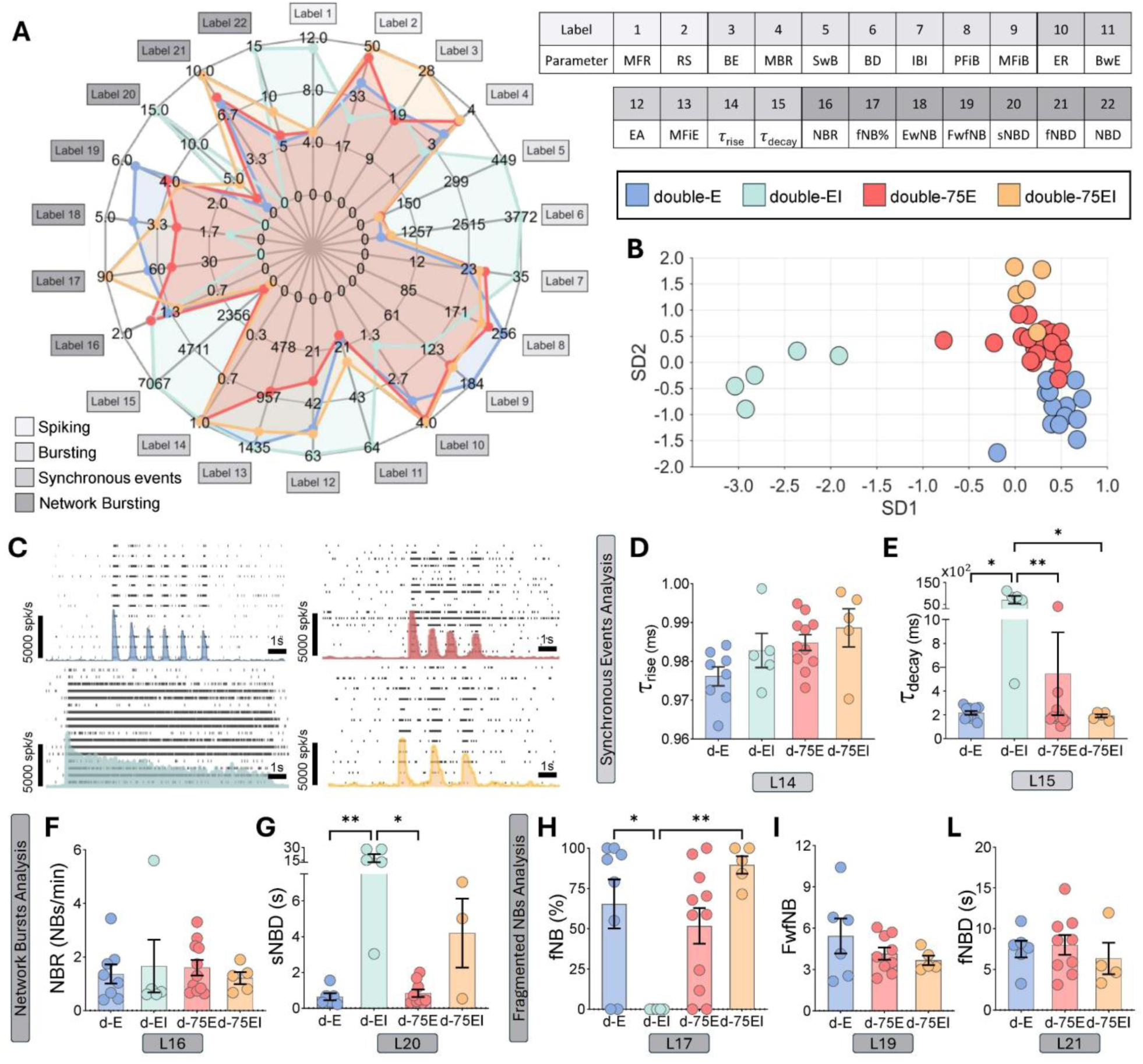
**A**) Radar plot of double-E, double-EI, double-75E, and double-75EI assembloids, representing average values of spontaneous activity features. **B**) Sparse Linear Discriminant Analysis classification for the considered assembloids based on parameters in panel A. **C**) Representative raster plots (showing 15 sec) and IFR profile (bin size 10 ms) for the considered assembloids. Raster plots show fragmented network bursts (fNBs) where individual peaks of the instantaneous firing rate (IFR) identify the fragments. **D-L**) Bar plots of rise time (**D**), decay time (E), Network Bursting Rate (NBR) (**F**), duration of non-fragmented single network bursts (sNBD) (**G**), percentage of fragmented network bursts out of the total detected (fNB%) (**H**), number of fragments within fNBs (FwfNB) (**I**), and duration of fNBs (fNBD) (**L**). In all bar plots, data are represented as mean ± SEM, while each dot represents one assembloid (* refers to p < 0.05; **p < 0.01, ***p < 0.001, ****p < 0.0001, One-way ANOVA test with Tukey’s correction or Kruskal-Wallis test with Dunn’s correction).

Sparse Linear Discriminant Analysis (SLDA) revealed a clear separation of double-EI assembloids from all other configurations (Fig. 5B). The other three configurations formed partially overlapping discernible groupings, with double-75E occupying an intermediate position between double-E and double-75EI. Ranking of discriminant feature contributions showed that network burst-related parameters were among the main contributors to group separation across all assembloids (Fig. S10).

We therefore further investigated the characteristics of network bursts across the different configurations.

Representative raster plots illustrated a markedly different network bursting pattern in double-EI assembloids compared with the other configurations (Fig. 5C). Double-EI assembloids exhibited long, continuous, non-fragmented network bursts, whereas the other configurations displayed network burst characterized by multiple consecutive fragments (fNBs). Quantitative analysis further highlighted these differences (Fig. 5D–L). Double-EI assembloids exhibited synchronous events with longer decay times (significant compared with all other configurations; Fig. 5E) and durations (significant compared with double-E and double-75E; Fig. 5G), consistent with the prolonged network bursts observed in the raster plots. Moreover, no fragmented network bursts were detected in double-EI assembloids, whereas these accounted for a substantial proportion of network bursts in the other three configurations (Fig. 5H).

Among the remaining configurations, only subtle variations were observed in network burst parameters. Double-E assembloids tended to exhibit shorter rise times than double-75E and double-75EI (Fig. 5D). No significant differences were observed in the number of fragments per fNB (Fig. 5I) or fNBD (Fig. 5L), although double-E showed a tendency toward a higher and more variable number of fragments per fNB.

## Discussion

In this work, we present a scaffold-free modular platform based on human-derived neurospheroids^32^. The system allows independent control over module number, spatial geometry and cellular composition. Our model is optimized for high-density MEA recordings, with accessible electrophysiological activity from each module. Beyond the development and validation of the platform, its electrophysiological characterization revealed distinct properties of inter-module communication and emergent network dynamics. Inter-module signal propagation followed a distance-dependent regime, and spontaneous activity revealed a leader-follower organization that could be modulated by electrical stimulation. Breadth of spontaneous neuronal network dynamics and complexity of evoked responses showed a non-linear dependence on modularity, reaching its highest values in triple-neurospheroid assembloids and being further influenced by spatial geometry. Finally, manipulating the cellular composition of individual modules differentially influenced spontaneous network dynamics. Together, these results establish a new modular platform and provide insights into how neuronal networks spontaneously connect and their architecture and cellular composition shape the emergent network dynamics.

The ability to independently control network architecture and cellular composition is particularly relevant in the context of neurological disorders, many of which involve altered communication between anatomically distinct brain regions^7,39^. Examples include disrupted cortico-thalamic communication in absence epilepsy^5^, altered interaction between cortex and striatum in Parkinson’s disease^6^, and dysfunction of cortical and subcortical circuits in Alzheimer’s disease^7^. Focal disorders such as focal epilepsy, in contrast, can originate from localized cortical regions subsequently altering cortico-cortical or cortico-hippocampal communication^40^. These disease mechanisms highlight the need for sophisticated experimental models that enable the reproduction and systematic manipulation of specific inter-regional interactions through three-dimensional organization, multiple cellular types, and defined communicating regions.

Organoid-based assembloids have provided important models for studying such inter-regional interactions, particularly during development^41^ and in disease-associated phenotypes^13–16,42,43^. However, in such self-organizing systems, cellular composition and spatial organization are intrinsically coupled, making it difficult to vary one parameter while keeping the others constant^21^. Moreover, their relatively long maturation times^20^, variability in cellular composition and architecture^12^, and limited electrophysiological accessibility^4,25,26,44,45^ can complicate the systematic investigation of how defined architectural features influence network communication^29^.

HiPSCs-derived neurospheroids offer a complementary approach, providing greater control over cellular composition and experimental conditions^24,28,32^. Previous studies have extended these models to interconnected networks using microchannel-based approaches, in which physically separated neurospheroids establish functional connections through guided neurite outgrowth^36,37,46–48^. Alternatively, neurospheroids have been assembled within collagen matrices, allowing direct fusion but requiring an external scaffold^24^. In this latter system, functional characterization relied mainly on calcium imaging, without detailed electrophysiological characterization of intra- and inter-module communication.

In contrast, our model enables direct, scaffold-free coupling of neurospheroids, allowing spontaneous neurite outgrowth and functional connectivity without microchannels or external matrices that guide or constrain their connections. This approach offers greater flexibility in assembling networks with increasing numbers of modules and different spatial arrangements, without requiring dedicated devices for each configuration. Moreover, the absence of external scaffolds avoids potential influences of supporting materials on neuronal growth and inter-module interactions^49,50^, allowing the investigation of functional connections established through spontaneous neurite outgrowth. Network architecture and cellular composition can be varied independently, allowing to systematically investigate how they shape neuronal network dynamics. Combined with module-resolved electrophysiological recordings using HD-MEAs, this approach enables detailed characterization of functional communication across modular neuronal networks under controlled experimental conditions.

### Direction of inter-module communication is controllable through electrical stimulation

During spontaneous activity, we found that the inter-module activity propagation followed a distance-dependent regime, with faster and more frequent propagation in the 3D-coupled than in the 2D-coupled modules. This is consistent with previous findings showing that in engineered 2D cortical networks, stronger physical coupling between modules leads to faster and more reliable signal transmission^1^.

Beyond confirming a functional connection between the modules, the spontaneous propagation revealed a consistent leader-follower hierarchy in double-neurospheroid assembloids, with one module preferentially initiating network burst events that subsequently propagated to the other. A comparable phenomenon has been described in 2D neuronal cultures, where a small and consistent subset of leader sites reliably initiates population network bursts^51^. Our results extend this concept from single leader cells to entire, physically distinct, modules within an assembloid.

While previous studies on organoid-based assembloids have mainly investigated directional communication through targeted perturbations^23,25^, our findings reveal an intrinsic functional asymmetry between interconnected neuronal modules, detectable directly from their spontaneous activity without external stimulation.

Moreover, we demonstrated that the direction of inter-module propagation could be reversed during targeted electrical stimulation of the follower module. During the post-stimulation recordings, the spontaneous leader-follower hierarchy showed a redistribution of network event initiation, with a lower percentage of events triggered by the leader with respect to the spontaneous phase. These findings demonstrate that targeted electrical stimulation can modify not only the direction of evoked propagation but also the balance of spontaneous inter-module leadership^52,53^. This is an important distinction from platforms that impose preferential directions of inter-module communication through engineered physical constraints, such as microchannels^36^, microfluidic chips coupled to HD-MEAs^31^, scaffold-based constructs or unidirectional interfaces^10,46,54^. In our system preferential directionality emerges spontaneously and can be modulated by electrical stimulation, offering a means of influencing inter-module communication without imposing a predefined structural direction. This ability to modulate spontaneous inter-module leadership offers opportunities to investigate functional interactions between neuronal modules with different identity or pathological phenotypes.

### Network complexity depends on modularity and spatial arrangement

Functional connection was preserved as the platform scaled up: in double-, triple- and quadruple-neurospheroid assembloids, stimulation of a single module recruited all other modules sequentially. In several organoid-based assembloid studies, increasing the number of connected modules has been associated with a monotonic increase in network activity. For example, striatal midbrain assembloids showed higher network bursting frequency and more spikes per burst than the corresponding single brain organoids^55^. In contrast, our results did not reveal a linear increase in activity; rather, triple-E assembloids tended to exhibit higher activity than double- and quadruple-E, whereas firing, bursting and network bursting frequencies remained comparable across all 75E-configurations. These findings suggest that increasing the number of interconnected modules does not necessarily lead to increased network activity, raising the question of how modularity influences more complex properties of network dynamics.

To address this question, we characterized the breadth of spontaneous activity dynamics and the complexity of evoked responses to electrical stimulation. We observed that the angular span, reflecting the diversity of spontaneous network dynamics, increased with the number of interconnected modules and reached a plateau at three modules. Similarly, PCI, reflecting the complexity of evoked network responses, reached its highest values in triple-neurospheroid assembloids, although statistically significant difference was observed only in 75E configurations.

These findings suggest a non-linear relationship between modularity and network complexity, consistent with theoretical frameworks in which maximal functional complexity arises from a balance between network integration and segregation, rather than from system size^3,56,57^. Previous experimental work has similarly shown that the dynamical richness of spontaneous activity in 2D modular cortical networks can peak at an intermediate level of inter-module coupling^1^. Although dynamical richness and PCI capture distinct aspects of network dynamics, both findings support the relevance of network organization in shaping functional complexity.

Finally, we found that quadruple-neurospheroid assembloids displayed different PCI values depending on their spatial arrangement, consistent with evidence that the specific topology of inter-modular connections shapes the complexity of network activity^47^. Within these assembloids, we also observed lower PCI values in directly stimulated modules compared with non-stimulated ones. Together, these observations suggest that the complexity of evoked responses depend on how activity is recruited and propagated across interconnected modules. Direct stimulation may elicit more stereotyped responses, whereas inter-module interactions could contribute to more complex spatiotemporal dynamics in indirectly recruited modules. Similarly, differences in the extent of inter-module contacts and degree of fusion at module interfaces may influence these functional interactions^48^, with more extensive connectivity potentially promoting more stereotyped responses and lower PCI values.

Together, these findings highlight that network complexity depends not only on the number of interconnected modules, but also on their spatial organization.

### Cellular composition shapes network activity

Beyond controlling network architecture, our modular platform allows neurospheroids with distinct neuronal compositions to be interconnected in different configurations, enabling the investigation of how cellular composition shapes emergent network dynamics.

Electrophysiological analysis revealed a clear influence of cellular composition on network dynamics. Double-EI assembloids exhibited a distinct electrophysiological profile, clearly separated from all other configurations in the SLDA. The remaining three groups formed partially overlapping but discernible groupings, with double-75E and double-75EI progressively shifting away from double-E along SD2, in association with increasing inhibitory content.

Connecting an excitatory (E) module to another E module (double-E) resulted in network bursts with a high degree of fragmentation, whereas coupling an E module to an inhibitory (I) module (double-EI) produced markedly different dynamics, characterized by long, non-fragmented network bursts with prolonged decay times. These findings highlight the marked influence of a spatially distinct inhibitory module on network burst organization within assembloids. Network burst fragmentation has previously been linked to enhanced short-term synaptic depression in purely excitatory 2D hiPSC-derived networks, with residual excitation contributing to the generation of successive fragments^38^. Introducing an inhibitory module may alter the interplay between recurrent excitation and synaptic depression, potentially reshaping the temporal organization of network bursts rather than simply suppressing neuronal activity. This is consistent with the established role of inhibitory neurons in packaging spiking activity into organized bursts^29,58,59^ and, more broadly, in shaping the timing, gain, and spatial organization of network activity^60^.

In contrast with the pronounced differences observed between double-E and double-EI assembloids, double-75E and double-75EI assembloids showed partially overlapping groupings in the SLDA and only minor, non-significant differences in network burst parameters. This suggests that the impact of adding an inhibitory module may depend on the cellular composition of the module to which it is connected.

Although double-EI and double-75E assembloids both contained excitatory and inhibitory neurons, they displayed noticeably different dynamics. One possible explanation lies in the timing of inhibitory integration and the spatial distribution of excitatory and inhibitory populations across modules. In double-75E, excitatory and inhibitory neurons were combined within each of the two 75E neurospheroids at DIV 0 and co-developed together for 9 weeks, allowing inhibitory neurons to become progressively integrated into the excitatory network^60^. Then, these two mature 75E modules were connected. In double-EI assembloids, by contrast, excitatory and inhibitory neurons matured separately in two distinct neurospheroids and were brought into contact only two days before recordings. These findings suggest that both the timing and modular organization of neuronal populations may contribute to shaping network dynamics.

### Conclusions and future perspectives

In this work, we established a scaffold-free modular platform based on human-derived neurospheroids, providing direct electrophysiological access to the functional dynamics of interconnected neuronal networks. By systematically varying the organization and composition of the system, we showed that inter-module activity follows a distance-dependent propagation regime and spontaneously develops a leader-follower organization that can be modulated by electrical stimulation. Increasing modularity revealed a non-linear relationship with network complexity, with the highest values observed in triple-neurospheroid assembloids and a further contribution of spatial geometry. Finally, manipulating cellular composition demonstrated that the identity and organization of the constituent neuronal populations strongly shape spontaneous network dynamics.

The modular nature of the platform provides considerable flexibility for extending the system to more complex and biologically relevant circuit configurations. Region-specific neurospheroids generated through established hiPSC differentiation protocols^61–64^ could be combined in defined architectures and derived from either healthy or patient-specific cells, potentially enabling the reconstruction of disease-relevant inter-regional circuits^43,65^ under controlled experimental conditions (e.g., neuromotor disorders^23^ such as amyotrophic lateral sclerosis^66^, absence^5^ or focal^40^ epilepsy, Parkinson’s^6,67^ or Alzheimer’s^7^ diseases). This would allow the contribution of regional identity, cellular composition, and network architecture to pathological inter-regional communication to be systematically investigated. The same modular strategy could also be extended beyond interactions between brain regions to reconstruct longer neural circuits involving central and peripheral neuronal populations. Finally, as HD-MEA recordings primarily capture activity accessible from the electrode surface, integration with three-dimensional electrophysiological recording technologies could provide functional access to increasingly complex modular architectures.

Overall, this work provides a flexible and electrophysiologically accessible experimental framework for constructing human modular neuronal networks and investigating how their architecture and cellular composition shape neuronal network dynamic, opening new opportunity for the study of intra- and inter-region communication in health and disease.

## Materials and Methods

### Cellular cultures

We received both *Ngn2*-positive and *Ascl1*-positive hiPSCs lines in frozen vials, kindly provided by Prof. Nadif Kasri (Radboud University Medical Centre, the Netherlands). The two hiPSCs lines were previously characterized and genetically modified to generate homogeneous populations of excitatory and inhibitory neurons thanks to the forced expression of the transcription factors Neurogenin-2 (*Ngn2*) and Achaete-scute homolog 1 (*Ascl1*)^58^. Both lines were generated from fibroblasts. Further details on the hiPSCs cultures origins and maintenance are reported in the Supplementary Information. Cells were pre-differentiated in glutamatergic and GABAergic neurons in 6-wells for three days through doxycycline (4 μg/ml, D9891, Sigma-Aldrich) and forskolin (10 μM, F6886, Sigma-Aldrich) treatment^5864,68^. After the three-day pre-differentiation period, the obtained early-stage human-derived neurons (iNs) were detached from the 6-wells to create the single-neurospheroids as described below. The following neuronal cultures maintenance is reported in the Supplementary Information.

### Assembloids generation and MEAs

We first realized single-neurospheroids, which represented the building blocks of our assembloids (Fig. 1A). Each neurospheroid was composed of 3·10^4^ cells, realized by mixing 70% of iNs with 30% of rat astrocytes (A). Three different building blocks were created following our experimental pipeline already adopted in previous studies^59^. We realized single-E by including only excitatory neurons, single-75E by plating 75% of glutamatergic neurons and 25% of GABAergic ones, and single-I by including only inhibitory neurons. The 3·10^4^ cells were plated in low-adhesion 96-wells to favour the self-organization into 3D structures^33,48^, and were let mature for 60 days *in vitro* (DIV). At DIV60, CorePlate 6-wells devices (3Brain GmbH) integrating 2304 recording electrodes were sterilized with 70% ethanol (1h) and UV-lights (45 min) and coated overnight with a mixture of human laminin (20 μg/mL, LN411, BioLamina) and poly-L-ornithine (50 μg/mL, P3655, Sigma-Aldrich)^53^. At DIV61^30^, to generate assembloids^18,69^ with 3D connection, two, three or four single-neurospheroids were moved in the same well five hours prior to the transfer on the active area of the MEAs. On the other hand, to create assembloids with 2D connection, two single-neurospheroids were directly moved on the active area of MEAs, avoiding the direct contact. The assembloids were moved from the low-adhesion 96-wells to high-density MEAs, which allowed to record the extracellular signal traces at high-resolution, thus collecting the activity across the 2D layer interfacing with the devices. In this context, also single-neurospheroids were plated as non-modular control group. Recordings were performed at DIV63, i.e., two days after the transfer on MEAs.

#### Spontaneous activity recordings and analysis

##### Recordings

The recordings were performed at DIV 63 with the HyperCAM Alpha system (3Brain GmbH). After a 10-min period of adaptation out of the incubator, the spontaneous activity was collected for 15 minutes (10 kHz sampling rate) in stable condition using a thermostat and a gas mixture cylinder (37°C, 5% CO2). During this phase, for each single-neurospheroid and for each module of double-, triple- and quadruple-neurospheroid assembloids we chose four electrodes with sustained spiking and bursting activity, suggesting a connection to the rest of the network and contribution to the collective activity^70^. The chosen electrodes were subsequently used as stimulation sites (see section below “*Electrical stimulation*”). All samples were electrically stimulated. Data were collected from 9 different batches, and the final dataset is reported in Figure 1F.

##### Data analysis

Data processing and feature extraction were carried out offline using a combination of BrainWave (3Brain GmbH), SpyCode^71^, and custom-written MATLAB scripts (The MathWorks, Natick, MA, USA). All data were pre-processed with a band-pass filtering 200 Hz – 3.5 kHz.

Spike detection relied on the Precision Timing Spike Detection (PTSD) algorithm^72^, with a detection threshold set at 7 standard deviations above the baseline noise level. Spike duration and refractory period were defined by a peak lifetime period of 2 ms and a minimum inter-spike interval of 2 ms, respectively. A channel was classified as active when its firing rate (i.e., spike detected per unit of recording time) exceeded 0.1 spikes/s (spk/s). The firing activity was summarized through the mean firing rate (MFR), obtained by averaging the firing rates across all active channels, alongside the total count of active electrodes (AE).

Burst detection was based on the logarithmic inter-spike interval (ISI) histogram^73^, applying a maximum ISI threshold of 100 ms and requiring at least 10 spikes per burst event. A channel was considered as bursting if more than 0.4 bursts/min were detected. From this analysis, several burst-related metrics were derived: the mean bursting rate (MBR, i.e., the number of bursts per minute), the fraction (%) of electrodes exhibiting bursting behaviour (BE), the burst duration (BD), the proportion (%) of spikes occurring outside bursts (random spikes, RS), the inter-burst interval (IBI, i.e., the temporal distance between two consecutive bursts), and measures of intra-burst firing dynamics, i.e., the number of spikes within each burst (SwB), the peak frequency intra-burst (PFiB), reflecting the maximum instantaneous firing rate within a burst, and the mean frequency intra-burst (MFiB), computed as the ratio of spike count to burst duration.

Synchronous events were identified by analysing the inter-burst-event interval distribution and requiring a minimum electrode participation of 30%. The resulting network-level parameters included the synchronous events rate (ER, computed as the number of synchronous events per recording time), the number of bursts within each synchronous event (BwE), the mean frequency intra-event (MFiE), computed as the ratio of spike count to event duration. Finally, the average synchronous event shape was characterized by averaging the instantaneous firing rate profile across all detected synchronous events (bin size of 10 ms). This yielded a Spike Timing Histogram (STH) profile, from which we extracted the event amplitude (EA), computed as the peak of the STH profile expressed in spikes/bin, the rise time (*τ*_rise_) and the decay time (*τ*_decay_) as previously described^59^.

Based on the detected synchronous events, two distinct patterns of network activity were identified according to their temporal organization (Fig. S2). The first consisted of isolated synchronous events characterized by a single peak, defined as single network bursts (sNBs). The second pattern consisted of multiple consecutive synchronous events occurring in rapid succession (within a temporal gap shorter than 2 seconds), defined as fragmented network bursts (fNBs). In the latter case, the entire sequence of multiple distinct synchronous events was merged into a single entity and considered as one network burst, with each constituent synchronous event retained as an individual *fragment*^38^. Through this network burst (NB) detection, we computed the Network Bursting Rate (NBR) as the number of NBs per recording time, the Network Burst Duration (NBD), and the mean number of synchronous events within network burst (EwNB).

Finally, to further characterize the two distinct patterns of network activity (sNBs and fNBs), pattern-specific metrics were extracted separately. These included the percentage of fNBs (fNB%, i.e., the fraction of fragmented network bursts relative to the total number of detected network bursts), the mean number of fragments within fNBs (FwfNB), the mean duration of sNBs (sNBD), and the mean duration of fNBs (fNBD).

### Sparse Linear Discriminant Analysis

To test whether assembloids could be separated based on their spontaneous activity, the per-culture feature set (firing-, burst-, synchronous-events- and network-burst-related metrics; see above) was classified by Sparse Linear Discriminant Analysis (SLDA), implemented in the SpaSM toolbox^74^. SLDA combines discriminant analysis with an elastic-net penalty (an L1 sparsity term and an L2 stabilization term δ), estimating discriminant directions jointly with an embedded selection of the most informative features, which is advantageous when the number of features approaches the number of samples. Missing values were imputed with the class mean, and features were normalized to unit Euclidean length. Classes were encoded as a dummy indicator matrix, and SLDA extracted K − 1 discriminant directions for K classes (two directions for the three groups). The two regularization parameters (sparsity level and δ) were optimized by random search over a hold-out split (70% train / 30% test), selecting the values that maximized test-set classification accuracy. The final model was fit on the full dataset (number of cultures × 22 features) using the optimized parameters (δ = 5.07 × 10⁻⁴).

Group separation was visualized by projecting cultures onto the first two discriminant directions (SD1, SD2). Global feature importance was quantified as the sum of absolute discriminant weights across directions, retaining only features with non-zero weight. Pairwise feature importance was additionally computed by projecting the inter-class centroid difference back onto the feature space, ranking, for each pair of groups, the features contributing most to their separation. The analysis was performed separately for (1) single-, double-, triple-, and quadruple-E; (2) single-, double-, triple-, and quadruple-75E; (3) double-E, double-EI, double-75, double-75EI.

### Network burst leader identification

To identify the leader and follower within double-neurospheroid assembloids, we adopted two complementary approaches based on network dynamics and transfer entropy, providing mutual confirmation of the classification (Fig. S6).

#### Dynamics-based method

We computed the instantaneous firing rate (IFR, bin size 10 ms) for both modules and, leveraging the previously performed network burst detection, we identified the temporal edges of each network burst. For each detected network burst in one module, we examined the IFR of the other. If a network burst was detected in the second module within a 10-second window, the first was assigned the role of leader for that event. After tallying all synchronous events, the module leading the majority was designated as the absolute leader.

#### Transfer Entropy (TE)-based method

As an independent confirmation of leader/follower assignment, directed information flow between the two modules of each double-neurospheroid assembloid was quantified by transfer entropy (TE; Schreiber, 2000), a directed measure equivalent to Granger causality for Gaussian processes^76^. For each module, spike trains were converted to IFRs (bin size 10 ms, Gaussian σ = 150 ms) and projected into a shared two-module PCA space (as described below); the first principal component (PC1) of each module was retained as its representative signal, and the two signals were truncated to a common length of 300 s. TE was estimated in both directions (module 1 → 2 and 2 → 1) from delay-embedded state-space reconstructions of the two PC1 signals (embedding dimension E = 3, time delay τ = 3, candidate lags 1–50). The module with the higher significant outgoing TE was designated as the leader, in agreement with the dynamics-based classification. Significance was assessed against a surrogate null distribution obtained by applying 500 bounded circular shifts of one signal relative to the other (random magnitude 1–5 s, random sign) and recomputing TE for each surrogate (Fig. S6). A directional TE was considered significant when it exceeded the 99th percentile of its surrogate distribution (one-sided, α = 0.01).

#### Electrical stimulation

##### Protocol

Electrical stimulation was delivered as train of 20 biphasic (positive-then-negative) current pulses (±35 μA, 240 μs per phase) at 0.1 Hz from the stimulation sites identified during the spontaneous activity recordings (see section above). The evoked activity was recorded for 3.20 minutes. For double-, triple-, and quadruple-neurospheroid assembloids, stimulation was performed sequentially delivering the stimuli from each module in the corresponding stimulation sites. Following the stimulation protocol, a 5-minute post-stimulus recording was acquired.

##### Evoked response analysis

This analysis was performed on double-neurospheroid assembloids with 2D (n= 8) and 3D (n=5) connection. Electrical stimulation was considered reliable only if at least 35% of the module’s electrodes were involved, ensuring that detected activity reflected coordinated network events rather than isolated spikes. From this evaluation, responsiveness was quantified as the percentage of stimuli that elicited a reliable response in the stimulated module. Stimuli that did not elicit a reliable response were discarded, and all subsequent analyses were restricted to reliable responses only. The evoked responses were analysed by computing, for each electrode, a post-stimulus time histogram (ePSTH) with bin size 4 ms over a 2.4 s window following each stimulus. ePSTHs of all electrodes were averaged across reliable responses to obtain a mean histogram (PSTH). ePSTH was evaluated in both stimulated and non-stimulated modules, to capture local and propagated responses. From the PSTH obtained, area was calculated as the sum of the spikes underlying the histogram, and latency was defined as the time of the first spike detected following stimulus delivery (ms). PSTH analyses were performed distinguishing between leader (L) and follower (F) stimulation, where L and F were identified during spontaneous activity (see above). Inter-module transmission reliability was additionally assessed as the proportion of stimuli that elicited an NB response in both the stimulated and the non-stimulated module within the same post-stimulus window, indicating successful signal propagation across the assembloid. Stimuli that did not result in a propagated response in the non-stimulated module were excluded from all propagation-related analyses described below. To evaluate how the distance between modules affects transmission speed, assembloids were grouped by inter-module distance: 0 µm corresponded to the 3D connection, while distances greater than 0 µm corresponded to the 2D connections. We computed the propagated response (%) as the proportion of stimuli that elicited an NB response in the stimulated module which then propagated to the non-stimulated module. Propagation delay was computed, in absolute value, as the temporal difference between the PSTH peak in the stimulated module and the corresponding peak in the non-stimulated module. Finally, we assessed network burst directionality by analyzing four phases: (1) spontaneous activity, (2) leader stimulation, (3) follower stimulation, and (4) post-stimulation recording period. Directionality in each phase was determined by the temporal sequence of module recruitment, with the module showing the earliest NB onset designated as the initiator of that event. From this evaluation, we computed the percentage of propagated NBs from the leader to follower.

#### Perturbational Complexity Index (PCI) analysis

The Perturbational Complexity Index (PCI) was computed for all stimulated assembloids following the approach described in Colombi et al. (2021)^77^. Electrodes with mean firing rate below 0.1 spk/s were excluded as inactive. For each active electrode, post-stimulus activity was evaluated within a 2.4 s window (bin 4 ms), and the resulting responses were averaged across stimuli to obtain a mean response matrix. A binary matrix SS was then derived from this matrix, with each entry indicating whether the corresponding electrode activation following the stimulus was significant. The complexity of the SS matrix was estimated using the Lempel-Ziv complexity algorithm. To allow comparison across conditions, the resulting value was normalized to the theoretical maximum complexity for a sequence of equal length and entropy, giving the PCI as:

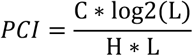

where C was the Lempel-Ziv complexity, L was the number of elements in the SS matrix, and H was the source entropy, given by:

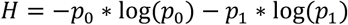

where p0 and p1 were the fractions of 0s and 1s in the SS matrix, respectively.

#### Dynamics trajectories and angular span quantification

The collective activity of each assembloid was represented as a trajectory in a shared low-dimensional state space, adapting the neural population dynamics framework^78^ to our *in vitro* recordings. For each sample, IFR profile of active electrodes (i.e., MFR ≥ 0.1 spk/s) was computed with a bin size of 10 ms and smoothing with a Gaussian kernel (σ = 200 ms). For double-, triple-, and quadruple-neurospheroid assembloids, the electrodes of all constituent modules were pooled into a single population. A shared latent space was built by Principal Component Analysis (PCA) separately for each basic unit (E and 75E). Within each system, electrodes were ranked by mean firing rate and the population was truncated to the lowest electrode count common to all systems of that composition, matching systems by functional activity rather than electrode identity. Each system was standardized independently (per-electrode z-score); all systems were concatenated and projected jointly, and the resulting scores were split back into the individual systems, expressing every trajectory in the same principal components (PCs).

The angular span was quantified in the PC1–PC2 plane using the median of the whole-time course of each trajectory as the origin. Samples near baseline (|PC1| below twice the standard deviation of PC1) were discarded, and the angle of each remaining sample relative to the origin was computed. The angular span was defined as 360° minus the largest angular sector containing no trajectory points, i.e., the angular extent effectively explored by the trajectory. Angular spans were computed and compared across single-, double-, triple-, and quadruple-neurospheroid assembloids.

#### Immunocytochemistry

Immunofluorescence staining was performed on single-E, single-75E, double-E and double-75E with both 2D and 3D connection.

##### Protocol

Glass supports were coated with poly-L-ornithine (PLO, 50 μg/mL, P3655, Sigma-Aldrich) and laminin (20 µg/mL, LN411, BioLamina) and incubated overnight^53^. The assembloids (previously assembled in the 96-wells for 6 hours) were transferred onto coated glass supports, using a wide-bore pipette tip. Samples were allowed to adhere and establish inter-module connections for two days prior to the immunostaining protocol. To visualize the structural connection and cell morphology in live samples, the 2D cultures were incubated with NeuroFluor™ NeuO (0.25 μM, 01801, STEMCELL Technologies). Instead, single neurospheroids and 3D connection double-neurospheroids were fixed with 4% paraformaldehyde for 2 hours at room temperature (RT) and permeabilized with 0.5% TritonX-100 for 1 hour. Subsequently, samples were exposed for 2 hours at RT to a Blocking Buffer Solution (BBS) consisting of 5% fetal bovine serum (FBS) and 0.5% TritonX-100 in PBS. The primary antibodies were diluted in BBS solution (2% FBS in PBS) and incubated overnight at 4°. The following antibodies were used: MAP2 mouse (1:200, HS-188 011, Synaptic System), GFAP guinea-pig (1:1000, 173 308, Synaptic System), and Anti-GABA rabbit (1:200, A2052, Sigma-Aldrich). The following secondary antibodies were used: Alexa Fluor 488 goat anti-mouse (1:700, A11029, Thermo Fisher Scientific), Alexa Fluor 546 goat anti-guinea pig (1:1000, A11075, Thermo Fisher Scientific), Alexa Fluor 633 goat anti-rabbit (1:500, A21070, Thermo Fisher Scientific). Secondary antibodies were incubated for 3 hours at RT together with DAPI (1:1000, D9542, Sigma-Aldrich) for nuclear staining.

##### Data acquisition

Assembloids were imaged using an Evident FLUOVIEW FV5000 laser scanning confocal microscope equipped with 4X (0.16 NA) and 20X (0.75 NA) objective. Fluorescence images were acquired using FV5000/Evident acquisition software as three-dimensional z-stacks at 2048 × 2048-pixel resolution, spanning a total depth of 150 µm with a z-step size of 1 µm. For each assembloid, z-stacks were collected through the central region whenever possible, selecting imaging planes that maximize the spheroid cross-sectional area. The acquired channels included DAPI, GFAP, MAP2, GABA, and additional markers as required for each experiment. When multiple fluorescence channels were acquired, sequential scanning was used where necessary to minimize spectral bleed-through. Acquisition parameters, including laser power, detector gain, offset, pinhole aperture, scan speed, pixel dwell time, image resolution, z-step size, and stack depth, were kept constant across all samples within each experimental comparison.

##### Data analysis

The image-processing package Fiji^79^ was used for further analysis of the acquired data. Each of the four channels was processed separately: background was subtracted, and brightness and contrast were adjusted until a clear, well-defined image was obtained for each channel. The processed channels were then merged, with individual colour intensities further adjusted to obtain a homogeneous composite image. Z-stacks were projected using the standard deviation method to generate the final representative images.

### Statistical analysis

Statistical analyses were performed using GraphPad Prism (GraphPad Software, San Diego, CA, USA). Data distribution was assessed using the Kolmogorov–Smirnov normality test. For non-normally distributed data, comparisons between two groups were performed using the Mann–Whitney test, while multiple group comparisons were assessed using the Kruskal–Wallis test with Dunn’s correction. For normally distributed data, unpaired t-test was used for pairwise comparisons, and one-way ANOVA with Tukey’s correction for multiple comparisons. Differences were considered statistically significant at p < 0.05. For PCI computation and comparison, since values were obtained from individual modules belonging to the same assembloids, we used a Linear Mixed Model to account for the non-independence of these measurements.

## Ethics Approval

We received the *Ngn2*-positive and *Ascl1*-positive hiPSCs lines in frozen vials, kindly provided by Prof. Nadif Kasri (Radboud University Medical Centre, the Netherlands). The genetically modified organism (GMO) approval under which the lines have been used is IG22-071. The two lines provided by our collaborators were previously characterized (Mossink, van Rhijn, et al., 2021). The lines were infected, according to a previously published protocol (Frega, Van Gestel, et al. 2017), with lentiviral constructs encoding rtTA combined with *Ngn2* (Control line 1) or Ascl1 (Control line 2) to generate doxycycline-inducible excitatory or inhibitory neurons arrays (Mossink, van Rhijn, et al., 2021, Mossink, Verboven, et al., 2021). Both lines were generated from reprogrammed fibroblasts. Control line 1 (C1, healthy 30-years-old female, Ngn2) was reprogrammed via episomal reprogramming (Coriell Institute for medical research, GM25256). Control line 2 (C2, healthy 51-years-old male, *Ascl1*) was reprogrammed via a non-integrating Sendai virus (KULSTEM iPSC core facility Leuven, Belgium, KSF-16-025). Karyotypes of hiPSCs lines were verified, and hiPSCs lines were tested for pluripotency and genomic integrity based on single nucleotide polymorphism arrays (Mossink, van Rhijn, et al., 2021, Mossink, Verboven, et al., 2021). We declare that the research was conducted in accordance with the principles embodied in the Declaration of Helsinki and in accordance with local statutory requirements. We received rat astrocytes in frozen vials, kindly provided by Prof. Anna Fassio. The experimental protocol was approved by the European Animal Care Legislation (2010/63/EU), by the Italian Ministry of Health in accordance with the D.L. 116/1992 and by the guidelines of the University of Genova (Prot. 75F11.N.6JI, 08/08/2018).

## Availability of data

The datasets used and analysed during the current study are available from the corresponding author on reasonable request.

## Acknowledgments

The authors wish to thank the Radboud University Medical Centre, in particular Prof. Nael Nadif Kasri, and Prof. Anna Fassio, for kindly supplying the hiPSCs cultures and rat astrocytes, respectively. We wish to thank Mrs. Linda Collo for her kind support with electrophysiological data acquisition.

## Authors’ contributions

**GP:** conception and design, cellular culturing and maintenance, electrophysiological data acquisition, data analysis and interpretation, validation, writing — original draft. **BG**: cellular culturing and maintenance, immunofluorescence images acquisition and analysis, electrophysiological data acquisition, data analysis and interpretation, writing — original draft. **LDM:** TE and angular spans analysis, writing — review and editing. **FF:** immunofluorescence images acquisition and analysis, writing — review and editing. **GZ**: PCI analysis, writing — review and editing. **MF**: design, interpretation of data, resources, supervision, writing — review and editing. **SM**: conception, interpretation of data, resources, supervision, writing — review and editing. All authors read and approved the final manuscript.

## AI statement

The authors declare that no artificial intelligence–based tools were used at any stage of the study, including design, data analysis, or manuscript preparation.

