## Supplementary Material for "Multi-modular human-derived assembloids as a scalable platform for modelling inter-regional network dynamics"


### Supplementary Materials & Methods

**Human induced pluripotent stem cells cultures.** We received both *Ngn2*-positive and Ascl1-positive hiPSCs lines in frozen vials, kindly provided by Prof. Nadif Kasri (Radboud University Medical Centre, the Netherlands). The two hiPSCs lines were previously characterized and genetically modified to generate homogeneous populations of excitatory and inhibitory neurons thanks to the forced expression of the transcription factors neurogenin-2 (Ngn2) and Achaete-scute homolog 1 (Ascl1)[23]. Both lines were generated from fibroblasts. Control line 1 (C1, healthy 30-years-old female) was reprogrammed via episomal reprogramming (Coriell Institute for medical research, GM25256). Control line 2 (C2, healthy 51-years-old male) was reprogrammed via a non-integrating Sendai virus (KULSTEM iPSC core facility Leuven, Belgium, KSF-16-025). The thawed hiPSCs cultures were resuspended into E8Flex medium (A2858501, Thermo Fisher Scientific) supplemented with E8 supplements (2%, Thermo Fisher Scientific), penicillin/streptomycin (1%, 15140122, Thermo Fisher Scientific), G418 (50 µg/ml, G8168, Sigma-Aldrich) and puromycin (0.5 µg/ml, P9620, Sigma-Aldrich). Glutamatergic neurons with cortical-like features were derived from C1 by overexpressing mouse neuronal determinant Ngn2 upon doxycycline (4 µg/ml, D9891**,** Sigma-Aldrich) treatment[67]. GABAergic neurons were derived from C2 by overexpressing mouse neuronal determinant Ascl1 (Addgene, 97329) upon doxycycline treatment and supplementation with forskolin (10 µM, F6886, Sigma Aldrich)[23]. The hiPSCs can be considered differentiated into neurons after approximately 3 weeks of doxycycline and forskolin treatment[67,69]. The cultures were maintained in the incubator at stable condition (37°C, 5.5% $CO_2$, 95% humidity atmosphere). The medium was refreshed at 50% every two days.

**Rat astrocytes culture.** Astrocytes were obtained from wild-type prenatal embryonic rats and were thawed and maintained in high glucose DMEM supplemented with penicillin/streptomycin (1%, 15140122, Thermo Fisher Scientific), stable L-Glutamine (1%, GlutaMax 100x, 35050038, Thermo Fisher Scientific) and Fetal Bovine Serum (FBS, 15%, A5256701, Thermo Fisher Scientific). At DIV 0, astrocytes were detached with Trypsin-EDTA (0.05%, 25300054, Thermo Fisher Scientific) and were mixed with the human-derived neurons (Fig. 1b) in a neurons:astrocytes ratio equal to 70:30.

**Neurospheroids maintenance.** During the first week, the neuronal 3D cultures were maintained in Neurobasal medium (21103049, Thermo Fisher Scientific) supplemented with B27 supplements (2%, 17504044, Thermo Fisher Scientific), penicillin/streptomycin (1%, 15140122, Thermo Fisher Scientific), GlutaMax (1%, 35050038, Thermo Fisher Scientific), human Brain-Derived Neurotrophic Factor (BDNF, 10 ng/ml, B3795, Sigma-Aldrich), human Neurotrophin-3 (NT-3, 10 ng/ml, SRP3128, Sigma-Aldrich), doxycycline (4 µg/ml, D9891, Sigma-Aldrich) and forskolin (4 µg/ml, F6886, Sigma-Aldrich). After 7 DIV, FBS (2%**,** A5256701, Thermo Fisher Scientific) was added to the aforementioned supplemented medium to support astrocytes. After 14 DIV, doxycycline and forskolin were removed from the medium. The neuronal cultures were stably maintained in the incubator (same conditions specified in the previous paragraph). The medium was refreshed at 50% each two days. No exclusion criteria were defined, and all spheroids were included in the analysis.

### Supplementary Figures

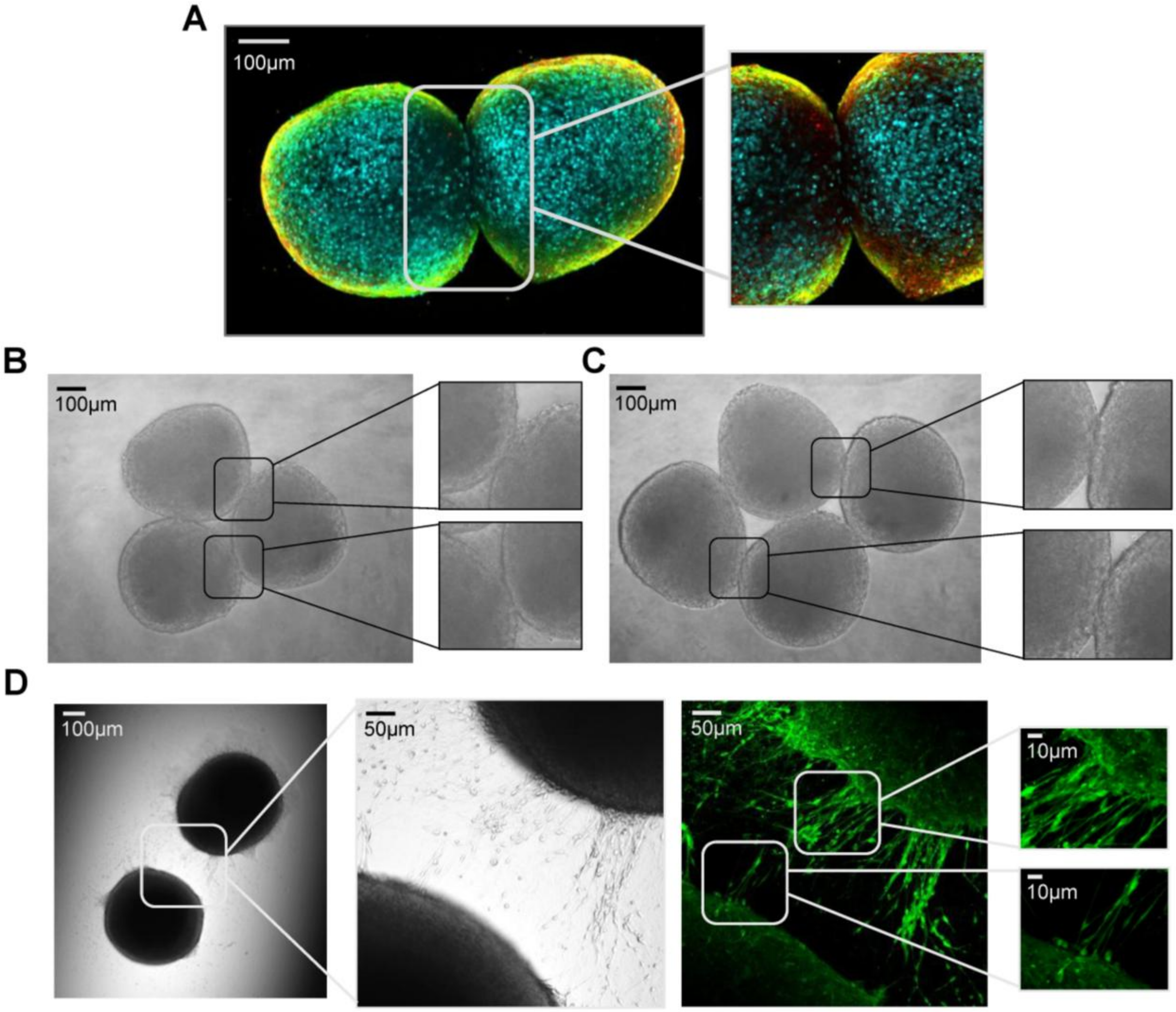


**Figure S1: (A)** Representative confocal images of double-75E neurospheroids stained with MAP2 (green), GFAP (red), GABA (yellow), and DAPI (cyan). **(B)** Triple-E assembloid. **(C)** Quadruple-E assembloid**. (D)** Confocal images of double-E neurospheroids during 2D contact connection (stained with NeuroFluor). Insets display high-magnification views of distinct inter-module contact zones. Scale bars: 100 µm.

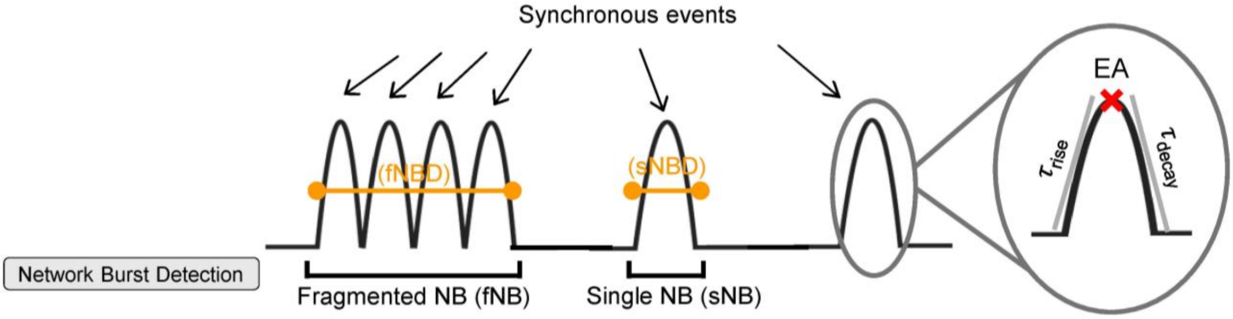


**Figure S2:** Schematic of synchronous event and network burst detection. Starting from the Instantaneous Firing Rate (IFR) profile (bin size 10 ms), a synchronous event was defined as an event involving at least the 30% of active electrodes. For each synchronous event (zoom on the right), the event amplitude (EA), the rise (Τrise) and decay (Τdecay) times were extracted. Subsequently, Network Bursts (NBs) were identified and classified as fragmented NBs (fNBs), composed of multiple consecutive synchronous events, or single NBs (sNBs), consisting of a single synchronous event. The duration of each NB was computed from its onset to its offset (fNBD and sNBD, in orange).

| | MFR | RS | BE | MBR | SwB | BD | IBI |
|---|---|---|---|---|---|---|---|
| Single-E | 6,12±1,40 | 32,42±10,32 | 21,42±12,93 | 5,89±2,72 | 72,67±12,49 | 756,1±286,7 | 14,70±4,52 |
| Double-E (2D connection) | 6,00±1,75 | 33,83±12,71 | 24,17±14,59 | 4,29±1,35 | 73,50±31,79 | 744,6±621,4 | 17,10±6,13 |
| Double-E | 4,82±1,17 | 37,88±10,97 | 19,25±17,91 | 3,06±0,77 | 59,94±12,73 | 387,3±230,1 | 23,16±6,76 |
| Double-EI | 11,19±3,32 | 25,80±5,11 | 19,60±8,38 | 2,38±0,86 | 448,80±219,29 | 3771,5±1262,7 | 34,11±7,01 |
| Triple-E | 5,58±1,67 | 47,67±21,43 | 10,87±3,70 | 4,39±1,60 | 46,47±29,79 | 437,9±447,3 | 22,13±12,82 |
| Quadruple-E | 3,13±0,87 | 49,38±24,89 | 8,50±3,66 | 2,86±1,49 | 39,57±9,61 | 216,4±43,8 | 21,37±9,15 |
| Single-75E | 5,34±1,56 | 34,46±16,29 | 27,77±11,83 | 6,01±2,37 | 54,00±25,04 | 627,5±322,5 | 17,10±9,40 |
| Double-75E (2D connection) | 6,31±0,86 | 50,00±9,92 | 21,83±1,95 | 3,25±1,19 | 84,17±28,95 | 392,3±113,4 | 18,37±2,94 |
| Double-75E | 4,81±2,77 | 46,14±15,51 | 17,45±11,54 | 3,55±2,17 | 62,18±57,06 | 626,4±638,2 | 27,01±13,36 |
| Double-75EI | 4,80±2,02 | 49,60±20,11 | 28,00±23,07 | 3,60±1,25 | 56,00±32,12 | 640,0±552,2 | 25,62±12,98 |
| Triple-75E | 5,14±1,76 | 39,00±9,47 | 11,50±3,43 | 3,35±1,32 | 66,00±11,98 | 524,6±229,2 | 24,42±10,29 |
| Quadruple-75E | 5,78±1,26 | 32,45±6,24 | 9,09±1,31 | 3,72±0,54 | 65,27±21,95 | 366,6±178,6 | 17,30±3,86 |

**Figure S3:** Summary of spontaneous electrophysiological activity across all experimental conditions. Data are reported as mean ± SEM. Abbreviations: MFR, mean firing rate; RS, regularity score; BE%, burst events percentage; MBR, mean burst rate; SwB, spikes within bursts; BD, burst duration; IBI, inter-burst interval.

| | PFiB | MFiB | ER | BwE | EA | MFiE | $\tau_{rise}$ | $\tau_{decay}$ |
|---|---|---|---|---|---|---|---|---|
| Single-E | 229,01±65,46 | 140,13±56,56 | 6,48±3,46 | 18,41±8,79 | 41,96±11,32 | 1186,48±680,62 | 0,99±0,004 | 245,81±68,89 |
| Double-E (2D connection) | 237,04±68,20 | 144,95±59,70 | 4,87±2,21 | 20,99±13,94 | 59,52±39,49 | 1385,20±637,85 | 0,99±0,007 | 309,12±285,89 |
| Double-E | 255,43±49,90 | 183,95±40,31 | 3,33±1,11 | 17,70±16,02 | 51,95±44,10 | 1415,15±294,50 | 0,98±0,008 | 210,93±60,29 |
| Double-EI | 187,69±52,05 | 117,07±31,46 | 1,66±1,97 | 63,43±69,82 | 62,45±30,55 | 1435,00±750,68 | 0,98±0,009 | 7066,07±3583,32 |
| Triple-E | 263,40±44,68 | 170,92±41,20 | 5,26±1,97 | 8,79±3,36 | 28,11±10,12 | 704,29±282,22 | 0,98±0,009 | 148,88±35,79 |
| Quadruple-E | 262,06±28,12 | 185,18±27,49 | 3,21±1,75 | 8,73±1,83 | 27,65±5,84 | 1160,31±266,31 | 0,98±0,008 | 124,03±25,82 |
| Single-75E | 198,01±63,70 | 112,09±46,98 | 6,37±3,12 | 25,69±10,40 | 50,66±23,58 | 1135,92±678,68 | 0,99±0,009 | 277,92±247,18 |
| Double-75E (2D connection) | 310,14±19,54 | 221,79±18,15 | 3,18±1,44 | 16,38±2,88 | 53,57±9,57 | 2525,09±737,58 | 0,98±0,004 | 253,84±52,96 |
| Double-75E | 228,52±70,64 | 150,18±59,54 | 3,91±2,45 | 16,24±11,02 | 33,02±14,06 | 896,90±379,92 | 0,98±0,007 | 544,50±1139,31 |
| Double-75EI | 215,58±89,01 | 154,39±77,62 | 3,98±1,46 | 27,60±28,68 | 54,07±39,19 | 1282,55±742,52 | 0,99±0,010 | 191,81±27,99 |
| Triple-75E | 238,33±28,09 | 159,06±22,74 | 3,68±1,61 | 10,96±5,01 | 32,30±9,07 | 991,22±397,40 | 0,98±0,010 | 255,91±200,43 |
| Quadruple-75E | 270,63±14,61 | 194,08±18,30 | 3,82±0,55 | 8,74±1,61 | 27,43±3,77 | 1093,68±227,51 | 0,98±0,007 | 177,39±46,56 |

**Figure S4:** Network burst characterization of assembloid cultures during spontaneous activity. Data are reported as mean ± SEM. Parameters include PFiB, percentage of spikes in bursts; MFiE, mean firing rate within events; events rate (ER), bursts within events (BwE), events amplitude (EA), mean firing rate within events (MFiE), rise time ($\tau_{rise}$), and decay time ($\tau_{decay}$)

| | NBR | fNB% | EwNB | FwfNB | sNBD | fNBD | NBD |
|---|---|---|---|---|---|---|---|
| Single-E | 1,61±0,72 | 81,34±19,73 | 4,27±1,90 | 4,84±1,77 | 1,60±0,91 | 11,70±3,75 | 10,00±4,14 |
| Double-E<br>(2D connection) | 1,45±0,66 | 63,92±25,18 | 4,72±3,79 | 6,03±3,57 | 1,92±1,73 | 16,56±20,65 | 14,08±21,53 |
| Double-E | 1,37±0,99 | 65,29±43,64 | 4,11±3,26 | 5,44±3,06 | 0,75±0,67 | 7,49±2,33 | 5,46±3,37 |
| Double-EI | 1,66±1,97 | 0,00±0,00 | 1,00±0,00 | n/a | 17,31±9,45 | n/a | 17,31±9,45 |
| Triple-E | 1,84±0,84 | 63,67±30,92 | 2,88±1,29 | 3,64±1,11 | 0,99±0,66 | 7,29±3,24 | 5,38±3,41 |
| Quadruple-E | 1,15±0,77 | 69,27±22,82 | 3,88±1,29 | 5,08±1,16 | 0,32±0,06 | 6,76±2,16 | 4,87±2,22 |
| Single-75E | 2,65±2,26 | 57,95±40,37 | 3,28±1,85 | 4,82±1,15 | 1,92±1,70 | 10,04±2,98 | 6,77±3,71 |
| Double-75E<br>(2D connection) | 0,83±0,45 | 74,32±15,27 | 4,08±0,89 | 5,17±0,93 | 1,38±1,62 | 7,18±2,02 | 5,57±2,01 |
| Double-75E | 1,60±0,92 | 51,78±35,76 | 2,71±1,43 | 4,15±1,55 | 2,08±3,48 | 7,99±3,53 | 6,13±4,34 |
| Double-75EI | 1,21±0,44 | 89,59±10,80 | 3,41±0,78 | 3,66±0,67 | 4,20±2,72 | 9,66±7,26 | 8,46±5,59 |
| Triple-75E | 1,13±0,48 | 64,10±38,25 | 4,03±2,41 | 4,66±2,30 | 1,54±1,78 | 7,21±3,60 | 6,11±3,40 |
| Quadruple-75E | 1,10±0,35 | 81,96±16,89 | 3,75±0,93 | 4,41±1,07 | 0,57±0,27 | 6,58±1,64 | 5,35±1,23 |

**Figure S5:** Network burst characterization of assembloid cultures during spontaneous activity. Data are reported as mean ± SD. Parameters include network burst rate (NBR, NB/min), percentage of fragmented network bursts (fNB%), number of events within network bursts (EwNB) and number of fragments within fragmented network bursts (FwfNB), duration of single network bursts (sNBD, s), duration of fragmented network bursts (fNBD, s), and mean network burst duration (NBD, s). n/a: not available (no fragmented network bursts detected).

| | Transfer Entropy | | | | Dynamics | | | |
| --- | --- | --- | --- | --- | --- | --- | --- | --- |
| Double | Sph1 → Sph2 | | Sph2 → Sph1 | | Sph1 → Sph2 | Sph2 → Sph1 | Match | Leader |
| Sample | TE value | p-value | TE value | p-value | value | value | | |
| 1 | $7.36*10^{-3}$ | $< 0.001$ | $1.08*10^{-2}$ | $< 0.001$ | 31,58 | 68,42 | ✓ | Sph2 |
| 2 | $1.01*10^{-2}$ | $< 0.001$ | $7.23*10^{-3}$ | $< 0.001$ | 96,15 | 3,85 | ✓ | Sph1 |
| 3 | $3.92*10^{-3}$ | $< 0.001$ | $1.95*10^{-3}$ | 0.432 | 78,95 | 21,05 | ✓ | Sph1 |
| 4 | $5.90*10^{-3}$ | 0.246 | $7.56*10^{-3}$ | 0.060 | 20 | 80 | ✓ | Sph2 |
| 5 | $7.55*10^{-3}$ | $< 0.001$ | $5.70*10^{-3}$ | $< 0.001$ | 78,95 | 21,05 | ✓ | Sph1 |
| 6 | $4.56*10^{-3}$ | 0.012 | $1.63*10^{-3}$ | 0.354 | 88,89 | 11,11 | ✓ | Sph1 |
| 7 | $3.67*10^{-3}$ | $< 0.001$ | $1.32*10^{-3}$ | 0.986 | 66,67 | 33,33 | ✓ | Sph1 |
| 8 | $1.59*10^{-2}$ | $< 0.001$ | $4.04*10^{-3}$ | 0.004 | 86,96 | 13,04 | ✓ | Sph1 |
| 9 | $7.78*10^{-3}$ | 0.038 | $1.40*10^{-2}$ | $< 0.001$ | 26,92 | 73,08 | ✓ | Sph2 |
| 10 | $5.27*10^{-2}$ | $< 0.001$ | $2.55*10^{-3}$ | 0.184 | 75 | 25 | ✓ | Sph1 |
| 11 | $1.74*10^{-3}$ | 0.022 | $8.37*10^{-3}$ | $< 0.001$ | 35,48 | 64,52 | ✓ | Sph2 |
| 12 | $4.72*10^{-3}$ | $< 0.001$ | $4.33*10^{-3}$ | $< 0.001$ | 71,43 | 28,57 | ✓ | Sph1 |
| 13 | $1.11*10^{-3}$ | 0.576 | $2.11*10^{-3}$ | 0.128 | 0 | 100 | ✓ | Sph2 |
| 14 | $6.15*10^{-3}$ | $< 0.001$ | $3.04*10^{-3}$ | 0.248 | 100 | 0 | ✓ | Sph1 |
| 15 | $4.69*10^{-3}$ | 0.002 | $4.95*10^{-3}$ | $< 0.001$ | 37,5 | 62,5 | ✓ | Sph2 |

**Figure S6:** Comparison between Transfer Entropy and dynamics-based directionality analysis in double-neurospheroid assembloids. For each sample, Transfer Entropy (TE) values and corresponding p-values were computed in both directions (Sph1 → Sph2 and Sph2 → Sph1) and compared with the directionality inferred from network dynamics. The ‘Match’ column indicates agreement between the two approaches, while the Leader column reports the module identified as the dominant initiator of network activity.

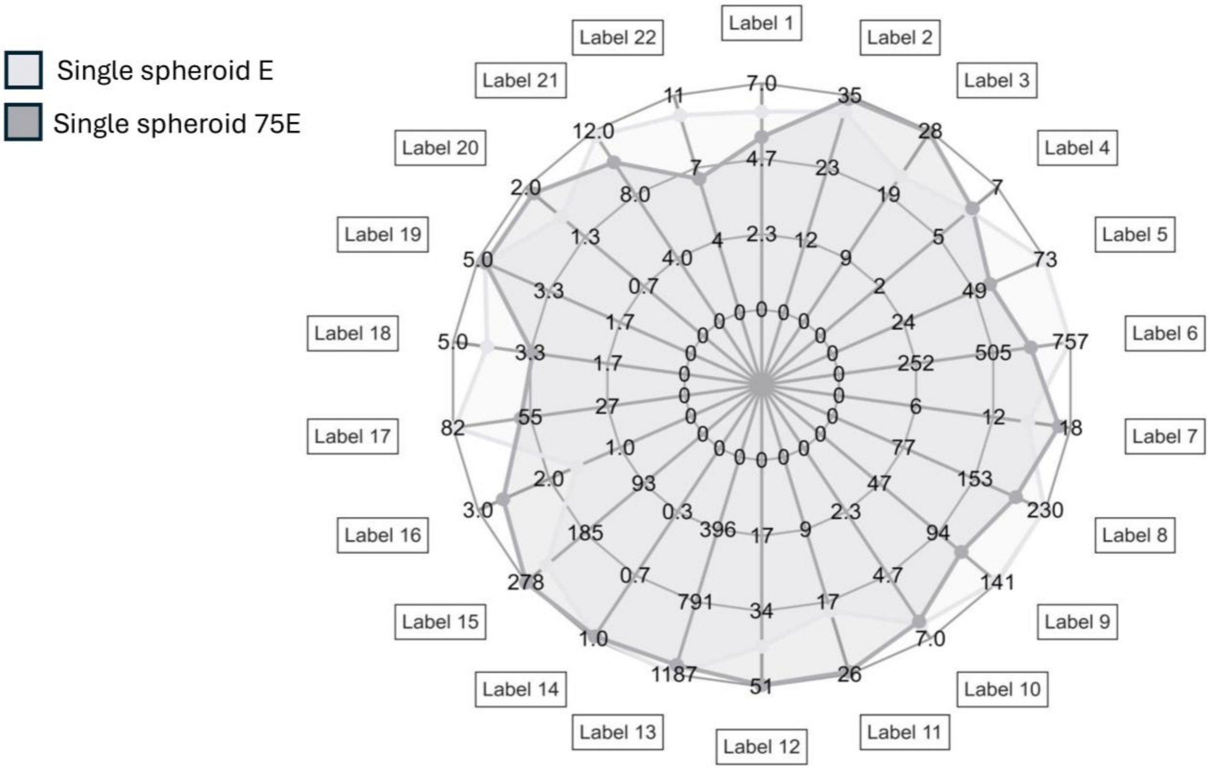


| Label | 1 | 2 | 3 | 4 | 5 | 6 | 7 | 8 | 9 | 10 | 11 | 12 | 13 | 14 | 15 | 16 | 17 | 18 | 19 | 20 | 21 | 22 |
|---|---|---|---|---|---|---|---|---|---|---|---|---|---|---|---|---|---|---|---|---|---|---|
| Parameters | MFR | RS | BE | MBR | SwB | BD | IBI | PFiB | MFiB | ER | BwE | EA | MFiE | $\tau_{rise}$ | $\tau_{decay}$ | NBR | fNB% | EwNB | FwfNB | sNBD | fNBD | NBD |

**Figure S7:** Radar plot of single-E and single-75E representing average values of spontaneous activity features.

| Label | 1 | 2 | 3 | 4 | 5 | 6 | 7 | 8 | 9 | 10 | 11 | 12 | 13 | 14 | 15 | 16 | 17 | 18 | 19 | 20 | 21 | 22 |
|---|---|---|---|---|---|---|---|---|---|---|---|---|---|---|---|---|---|---|---|---|---|---|
| Feature | MFR | RS | BE | MBR | SwB | BD | IBI | PFiB | MFiB | ER | BwE | EA | MFiE | $\tau_{rise}$ | $\tau_{decay}$ | NBR | fNB% | EwNB | FwfNB | sNBD | fNBD | NBD |

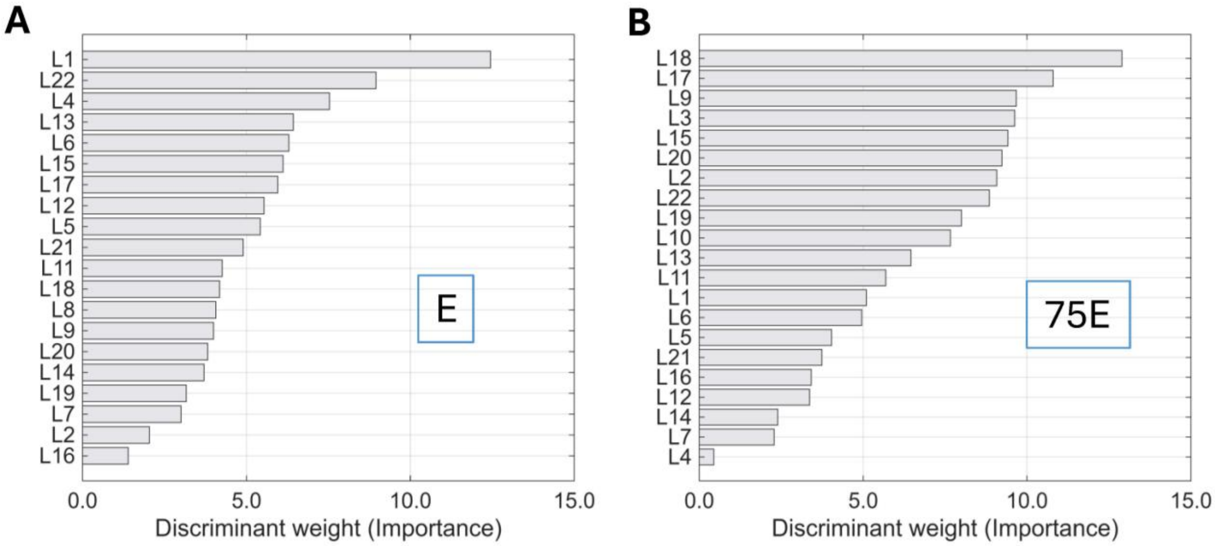


**Figure S8:** Feature importance analysis performed on single-, double-, triple- and quadruple- assembloids with ‘E’ (A) and ‘75E’ (B) building blocks. Electrophysiological features were ranked according to their discriminant weight in E (**A**) and 75E (**B**) system configurations. Bar plots report the global importance of each feature.

#### PAIRWISE FEATURE IMPORTANCE E

> Single vs. Double

| | | |
|---|---|---|
| 1. | Rise_tau | (Score: 6.5333) |
| 2. | Mean_frequency_intra_burst | (Score: 6.4107) |
| 3. | MFiE | (Score: 6.1722) |
| 4. | NBD | (Score: 6.0738) |
| 5. | MBR_burst_min | (Score: 5.9117) |

> Single vs. Triple

| | | |
|---|---|---|
| 1. | MFR_spike_sec | (Score: 13.4043) |
| 2. | BD_msec | (Score: 11.2246) |
| 3. | NBD | (Score: 9.7058) |
| 4. | MFiE | (Score: 8.4390) |
| 5. | Spike_per_burst | (Score: 7.8084) |

> Single vs. Quadruple

| | | |
|---|---|---|
| 1. | NBD | (Score: 10.6542) |
| 2. | fNB | (Score: 7.5551) |
| 3. | Rise_tau | (Score: 6.8033) |
| 4. | Peak_frequency_intra_burst | (Score: 6.0661) |
| 5. | MFiE | (Score: 5.5124) |

> Double vs. Triple

| | | |
|---|---|---|
| 1. | BD_msec | (Score: 10.8822) |
| 2. | MFR_spike_sec | (Score: 9.6043) |
| 3. | BwE | (Score: 7.0501) |
| 4. | Decay_tau | (Score: 6.8911) |
| 5. | Spike_per_burst | (Score: 6.2036) |

> Double vs. Quadruple

| | | |
|---|---|---|
| 1. | MFR_spike_sec | (Score: 5.5555) |
| 2. | fNBD | (Score: 5.4558) |
| 3. | EwNB | (Score: 5.3388) |
| 4. | Decay_tau | (Score: 4.9655) |
| 5. | fNB | (Score: 4.8257) |

> Triple vs. Quadruple

| | | |
|---|---|---|
| 1. | MFR_spike_sec | (Score: 15.1597) |
| 2. | BD_msec | (Score: 9.8229) |
| 3. | Spike_per_burst | (Score: 6.9728) |
| 4. | BwE | (Score: 6.5350) |
| 5. | MBR_burst_min | (Score: 5.3801) |

#### PAIRWISE FEATURE IMPORTANCE 75E

> Single vs. Double

| | | |
|---|---|---|
| 1. | BE_perc | (Score: 5.6772) |
| 2. | Decay_tau | (Score: 5.1417) |
| 3. | Mean_frequency_intra_burst | (Score: 4.5694) |
| 4. | EwNB | (Score: 4.0633) |
| 5. | BwE | (Score: 3.9530) |

> Single vs. Triple

| | | |
|---|---|---|
| 1. | EwNB | (Score: 9.8855) |
| 2. | NBR_NB_min | (Score: 8.0132) |
| 3. | RS | (Score: 6.8265) |
| 4. | FwfNB | (Score: 4.9804) |
| 5. | MFR_spike_sec | (Score: 4.8000) |

> Single vs. Quadruple

| | | |
|---|---|---|
| 1. | RS | (Score: 14.1242) |
| 2. | NBR_NB_min | (Score: 11.0367) |
| 3. | BE_perc | (Score: 10.4743) |
| 4. | Mean_frequency_intra_burst | (Score: 10.3828) |
| 5. | Decay_tau | (Score: 8.3024) |

> Double vs. Triple

| | | |
|---|---|---|
| 1. | EwNB | (Score: 13.9488) |
| 2. | sNBD | (Score: 6.6945) |
| 3. | FwfNB | (Score: 6.0628) |
| 4. | NBR_NB_min | (Score: 5.1214) |
| 5. | fNB | (Score: 4.9616) |

> Double vs. Quadruple

| | | |
|---|---|---|
| 1. | RS | (Score: 11.4814) |
| 2. | NBR_NB_min | (Score: 8.1450) |
| 3. | NBD | (Score: 7.4641) |
| 4. | Mean_frequency_intra_burst | (Score: 5.8134) |
| 5. | EA | (Score: 5.2440) |

> Triple vs. Quadruple

| | | |
|---|---|---|
| 1. | EwNB | (Score: 13.7268) |
| 2. | Mean_frequency_intra_burst | (Score: 10.3469) |
| 3. | sNBD | (Score: 9.8586) |
| 4. | fNB | (Score: 9.6285) |
| 5. | FwfNB | (Score: 7.6114) |

**Figure S9:** Feature importance analysis for single-, double-, triple- and quadruple- assembloids with ‘E’ (left) and ‘75E’ (right) building blocks. The tables summarize the five most discriminant parameters identified in pairwise comparisons between experimental groups. Higher discriminant weights indicate a greater contribution of the corresponding feature to group separation.

| Label | 1 | 2 | 3 | 4 | 5 | 6 | 7 | 8 | 9 | 10 | 11 | 12 | 13 | 14 | 15 | 16 | 17 | 18 | 19 | 20 | 21 | 22 |
|---|---|---|---|---|---|---|---|---|---|---|---|---|---|---|---|---|---|---|---|---|---|---|
| Feature | MFR | RS | BE | MBR | SwB | BD | IBI | PFiB | MFiB | ER | BwE | EA | MFiE | $\tau_{rise}$ | $\tau_{decay}$ | NBR | fNB% | EwNB | FwfNB | sNBD | fNBD | NBD |

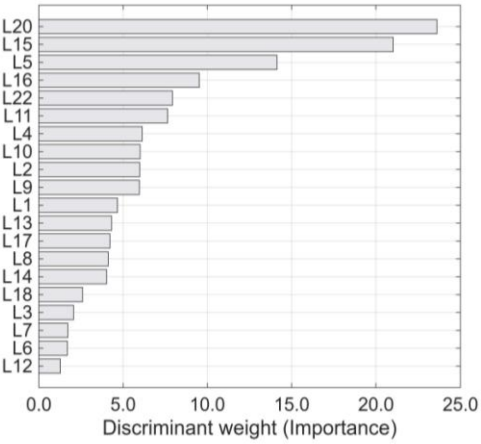


PAIRWISE FEATURE IMPORTANCE

> Double-75E vs. Double-75EI

1. sNBD (Score: 29.4837)
2. Decay_tau (Score: 27.6600)
3. Spike_per_burst (Score: 12.6763)
4. NBD (Score: 8.0716)
5. MFR_spike_sec (Score: 6.8211)

> Double-75E vs. Double-E

1. sNBD (Score: 10.5906)
2. NBD (Score: 9.4634)
3. NBR (Score: 6.5495)
4. RS (Score: 5.0779)
5. Mean_frequency_intra_burst (Score: 5.0532)

> Double-75E vs. Double-EI

1. Spike_per_burst (Score: 23.0155)
2. BwE (Score: 13.0692)
3. NBR (Score: 11.0021)
4. MBR_burst_min (Score: 7.1007)
5. Decay_tau (Score: 6.9602)

> Double-75EI vs. Double-E

1. sNBD (Score: 40.0742)
2. Decay_tau (Score: 26.8989)
3. NBD (Score: 17.5351)
4. RS (Score: 11.4480)
5. MBR_burst_min (Score: 8.9369)

> Double-75EI vs. Double-EI

1. sNBD (Score: 33.1279)
2. Decay_tau (Score: 20.6998)
3. NBD (Score: 12.8253)
4. MBR_burst_min (Score: 11.6493)
5. Spike_per_burst (Score: 10.3393)

> Double-E vs. Double-EI

1. Spike_per_burst (Score: 19.1811)
2 BwE (Score: 11.2498)
3. sNBD (Score: 6.9463)
4. NBR (Score: 6.8355)
5. Decay_tau (Score: 6.1992)

**Figure S10:** Feature importance analysis of double-E, double-EI, double-75E and double-75EI. Electrophysiological features were ranked according to their discriminant weight. Bar plots report the global importance of each feature, while the tables summarize the five most discriminant parameters identified in pairwise comparisons between experimental groups. Feature labels correspond to the electrophysiological parameters listed at the top of the figure. Higher discriminant weights indicate a greater contribution of the corresponding feature to group separation.

### Glossary

| ***Parameter*** | ***Short Name*** | ***Unit*** | ***Computation*** |
| --- | --- | --- | --- |
| *Instantaneous Firing Rate* | IFR | spikes/s | Number of spikes per second at a given moment in time |
| *Active Electrodes* | AE | # | Total count of electrodes with firing rate > 0.1 spk/s |
| *Mean Firing Rate (L1)* | MFR | spikes/s | Average of the firing rates across all active electrodes |
| *Random Spikes (L2)* | RS | % | Percentage of spikes occurring outside bursts |
| *Bursting Electrodes (L3)* | BE | % | Fraction of electrodes exhibiting bursting behavior (> 0.4 bursts/min) |
| *Mean Bursting Rate (L4)* | MBR | bursts/min | Number of bursts per minute |
| *Spikes within Burst (L5)* | SwB | # | Number of spikes within each burst |
| *Burst Duration (L6)* | BD | s | Duration of the bursts |
| *Inter-Burst Interval (L7)* | IBI | s | Temporal distance between two consecutive bursts |
| *Peak Frequency Intra-Burst (L8)* | PFiB | spikes/s | Maximum instantaneous firing rate within a burst |
| *Mean Frequency Intra-Burst (L9)* | MFiB | spikes/s | Ratio of spike count to burst duration |
| *Synchronous Events Rate (L10)* | ER | Sync events/min | Number of synchronous events per recording time |
| *Bursts within Synchronous Events (L11)* | BwE | # | Number of bursts within each synchronous event |
| *Event Amplitude (L12)* | EA | spikes/bin | Peak of the average synchronous event shape (STH profile) |
| *Mean Frequency Intra-Event (L13)* | MFiE | spikes/s | Ratio of spike count to synchronous event duration |

| | | | |
|---|---|---|---|
| *Rise Time (L14)* | $\tau_{rise}$ | s | Rise time of the average synchronous event shape (STH profile) |
| *Decay Time (L15)* | $\tau_{decay}$ | s | Decay time of the average synchronous event shape (STH profile) |
| *Network Bursting Rate (L16)* | NBR | NBs/min | Number of network bursts (NBs) per recording time |
| *Fragmented Network Burst Percentage (L17)* | fNB% | % | Fraction of fNBs relative to the total number of detected network bursts |
| *Synchronous Events within Network Burst (L18)* | EwNB | # | Mean number of synchronous events within a network burst |
| *Fragments within Fragmented Network Burst (L19)* | FwfNB | # | Mean number of fragments (synchronous events) within fNBs |
| *Single Network Burst Duration (L20)* | sNBD | s | Mean duration of sNBs (NBs with a single synchronous events) |
| *Fragmented Network Burst Duration (L21)* | fNBD | s | Mean duration of fNBs (NBs with multiple synchronous events) |
| *Network Burst Duration (L22)* | NBD | s | Mean duration of network bursts (NBs) |
| *Post-Stimulus Time Histogram Area* | PSTH area | spikes | Sum of the mean PSTH histogram, averaged across recording electrodes |
| *Latency* | Latency | s | Time corresponding to the first occupied bin of the mean PSTH |
| *Propagation Delay* | $\Delta t$ | s | Temporal difference between the PSTH peak in the stimulated and non-stimulated spheroid |
| *Transfer Entropy* | TE | Bits | Directed measure of information flow from one module to another |
| *Perturbational Complexity Index* | PCI | Adimensional | Complexity of evoked network dynamics |
